# Macrophage phenotype separates tumor fragmentation from invasion in glioblastoma-immune spheroids and hydrogels

**DOI:** 10.64898/2026.12.18.775261

**Authors:** Shashaank A. Venkatesh, Alexander M. Cryer, Michelle Z. Dion, Jacqueline J. Li, Cassandra Gaxiola, Arbri Kopliku, Jessie Ong, Zhenyu Han, Natalie Artzi

## Abstract

Glioblastoma (GBM) spreads either as a connected front or as dispersed tumor fragments, a distinction that influences its resectability and recurrence, yet what determines this architecture is largely unknown. Motivated by analyses of human spatial transcriptomic datasets and orthotopic glioma imaging, here we show in murine co-cultures that myeloid cells shape these patterns. At 25-50% macrophages, inflammatory (M1-like) macrophages produced smaller, more numerous fragments than repair-associated (M2-like) macrophages. In a collagen-hyaluronic acid hydrogel, M1-like cultures fragmented and occupied less area, whereas M2-like cultures stayed connected and occupied more, showing that fragmentation and spread are separable. Fragments were viable at day 1, and macrophages added to preformed spheroids did not disassemble them, indicating that myeloid cells act as tumors assemble. Doxorubicin and a stimulator-of-interferon-genes (STING) agonist altered the compactness of established tumor-macrophage structures in a macrophage-state-dependent manner. Lattice simulations showed that local myeloid weakening of tumor-tumor cohesion is sufficient to produce this fragmentation. Our findings suggest that measuring the fragmentation of glioblastoma alongside the extent of its spread in patient tissue could reveal whether the pattern of spread provides prognostic information.

## 1. INTRODUCTION

Glioblastoma (GBM) is a primary brain tumor that, despite multimodal therapy involving surgery, radiation, and temozolomide-based therapy, has a dismal prognosis with a 5-year survival of 5-10% and a median overall survival of 14 months from diagnosis [1–3]. A defining feature of GBM is its diffuse invasion into surrounding brain tissue, which limits gross total resection and contributes to near-universal recurrence [2]. GBM invasion is typically quantified by tumor spread or overall tumor burden; however, invading tumors can adopt distinct spatial architectures, ranging from relatively cohesive, connected structures to highly dispersed, multicentric fragments [4,5]. Whether a tumor spreads as a cohesive front or as a dispersed collection of smaller structures may impact its resectability and recurrence pattern. Myeloid-derived cytokines have been linked to the induction of mesenchymal states, detachment of tumor cells and invasive movement [6–8]. How myeloid cells shape the architectural mode of the tumor mass (cohesive versus fragmented), separately from invasive burden, remains unclear, although in lung and pancreatic cancer spheroids macrophages have been observed to promote the nucleation of multiple tumor aggregates through integrin-dependent adhesion [9]. Whether this extends to GBM, whether macrophage state matters, and whether architecture and spread can be separated are open questions.

The GBM microenvironment, including immune cells, stromal cells, and the extracellular matrix (ECM), is increasingly recognized as an active regulator of tumor progression and invasion rather than a passive bystander. GBM cells remodel the surrounding ECM through MMP-2 and MMP-9 activity, which cleave collagen IV and other basement membrane components to create more open paths for invasion [10]. This remodeling is not purely intrinsic to tumor cells: paracrine signaling between GBM cells and reactive astrocytes in the tumor microenvironment (TME) upregulates astrocytic MMP expression, suggesting that GBM tumors directly exploit neighboring stromal cells’ machinery to invade healthy tissue [11]. However, how other TME populations (especially myeloid cells) alter the tumor mass’s physical organization remains poorly understood [12–14].

Within the GBM TME, the myeloid compartment is dominated by two populations: brain-resident microglia and peripherally recruited macrophages. In newly diagnosed tumors, microglia are a major fraction, particularly at the invasive margin and in early lesions [15]. As tumors progress and recur, peripherally recruited macrophages increasingly populate the tumor, occupy spatially distinct niches (e.g., tumor core versus invasive margin) [16–18], and exhibit functionally distinct phenotypes from resident microglia [18–20]. These two populations are difficult to distinguish because they share many surface markers, such as Iba1, CD11b, CD45, and CX3CR1, which complicates their separation by marker-based approaches alone. Despite this shift in myeloid composition over disease course, GBM remains highly invasive across disease stages, suggesting that tumor-promoting myeloid function may not be restricted to a single immune cell identity. Myeloid abundance, macrophage polarization state, and immunosuppressive signaling have each been associated with aggressive GBM behavior [17,21,22].

The physical properties of the GBM microenvironment also change substantially during tumor progression and represent an underexplored therapeutic dimension. ECM stiffness increases with GBM severity, driven in part by elevated tenascin C and hyaluronic acid (HA) deposition downstream of hypoxia-inducible factor 1a (HIF1a) [23]. This stiffening directly promotes invasive capacity: Ulrich et al. showed that stiffer substrates enhance invasion by increasing actomyosin contractility and focal adhesion formation through integrin-mediated mechanosensing [24], and the mechanosensitive ion channel Piezo1 is itself further upregulated by increasing substrate stiffness, creating a feed-forward loop between matrix stiffening and tumor mechanosensitivity [25]. Myeloid cells actively participate in this mechanical landscape: integrin-mediated adhesion between macrophages and tumor cells has been measured at nanonewton force scales and has been shown to shape aggregate formation [9]. This suggests that myeloid cells could shape GBM architecture not only through soluble signaling, but also through direct, local mechanical effects on tumor cohesion. We therefore hypothesized that myeloid cell abundance and activation state shape not only the extent of GBM invasion, but also its architectural mode, biasing tumors toward either a connected, cohesively invading structure or a fragmented, multicentric pattern of dispersal.

In three-dimensional hydrogels, matrix properties and cell composition can be varied independently, allowing controlled assessment of the relationship between myeloid state/abundance and tumor invasive architecture [26–28]. HA-based and collagen-based hydrogels have been used to model GBM invasion and relate matrix stiffness, composition and dimensionality to tumor cell behavior [29,30]. Most of these models study tumor cells alone or with a stromal population (e.g. astrocytes, pericytes) and, for those that have included immune cells, have not assessed how immune cells change tumor architecture [31,32]. We therefore used a collagen I-methacrylated HA (MeHA) composite, where collagen I provides a fibrillar network that cells can remodel and migrate along, and HA, which is enriched in the GBM microenvironment, enables photocrosslinking after methacrylation.

We first asked whether tumor architecture and myeloid programs are related in patients, using two public human spatial transcriptomic cohorts (Fig. 1A). Tumor architecture (how fragmented tumor-enriched regions were) and myeloid transcriptional programs each varied widely across and within patients, but the cohorts were too small to detect or exclude an association between the two. These tissue data therefore served as motivation, and our main results come from controlled co-cultures in which we varied two factors independently: the starting abundance of myeloid cells and macrophage activation state (M1-like or M2-like). Tumor-myeloid spheroids were first formed in suspension, so that aggregation could be studied on its own and baseline size measured, and were then embedded in a collagen I-MeHA hydrogel to test spread through a three-dimensional matrix. We complemented these experiments with orthotopic glioma imaging and minimal computational cell-adhesion models. *In vitro*, increasing myeloid abundance destabilized tumor architecture, and macrophage state biased the outcome toward dispersed fragmentation (M1-like) or cohesive, protrusive spread (M2-like). Local myeloid weakening of tumor cohesion was sufficient to reproduce this transition in silico. Since cohesion is in principle perturbable, we also tested whether established tumor-macrophage cultures respond differently to two mechanistically distinct agents depending on macrophage state: doxorubicin, which acts directly on cells [33,34], and a cGAS-STING agonist, which activates innate immune signaling in macrophages [35,36]. Taken together, these in vitro findings identify myeloid-dependent tumor cohesion as a measurable feature of tumor architecture and define cohesive and fragmented modes of spread that patient studies can now test.

**Figure 1:**
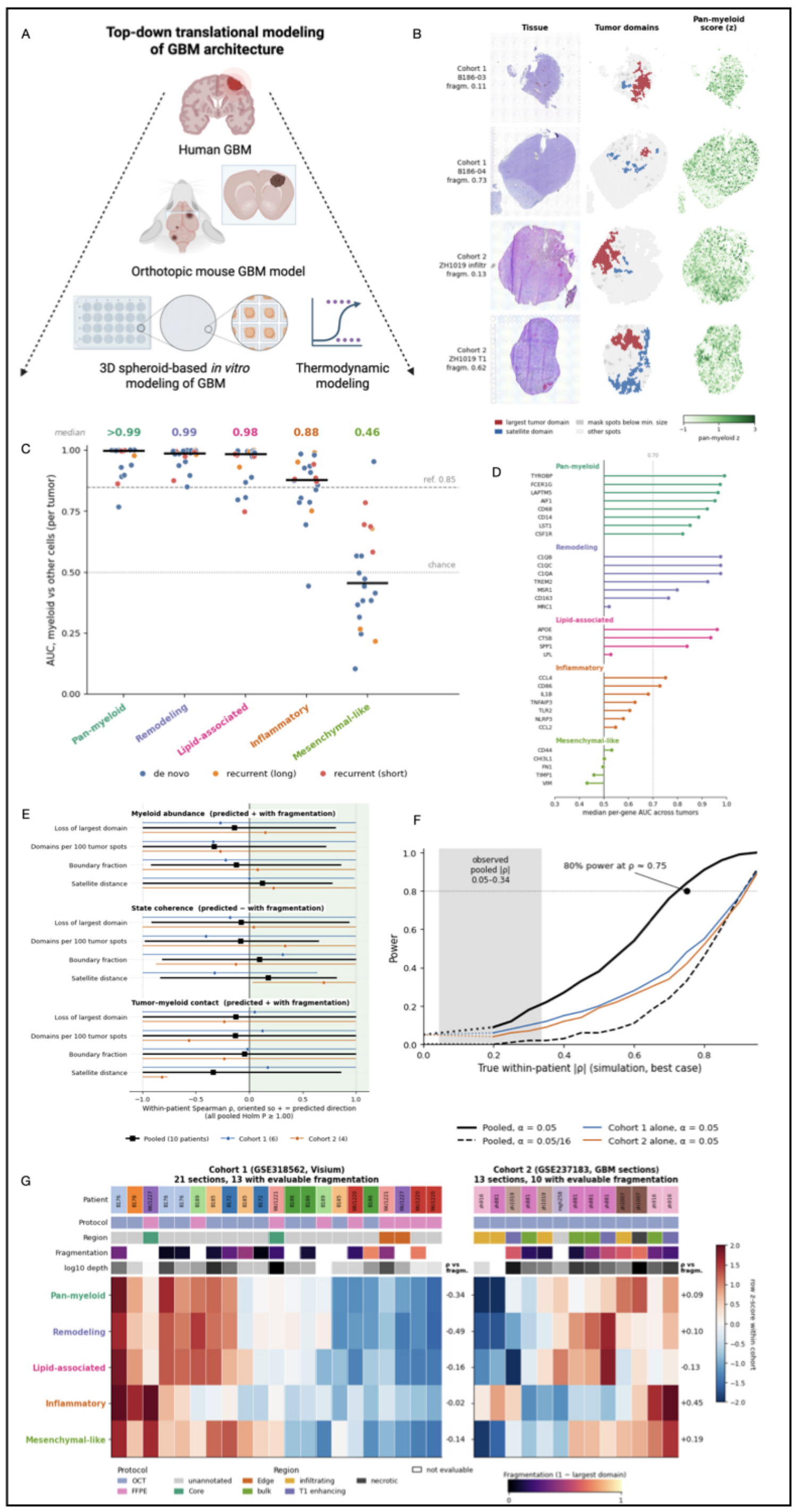
Human GBM varies in tumor architecture and myeloid programs, public Visium cohorts cannot test their association. (A) Top-down translational framework integrating human spatial transcriptomics, orthotopic glioma models, tumor-myeloid spheroid assays, three-dimensional invasion assays, and a minimal computational cell-adhesion model of GBM architectural remodeling. (B) Visium sections from two public GBM cohorts (Cohort 1, GSE318562; Cohort 2, GSE237183). Columns show tissue (white-balanced for display), tumor domains (red, largest domain; blue, satellite domains; grey, mask spots below the minimum domain size), and the pan-myeloid score (z within section). (C) Area under the ROC curve (AUC) for separating myeloid from other cells with each program score in dissociated human GBM (GSE278450; 20 tumors with at least 50 typed myeloid cells; bar *= median, dashed line = 0.85 reference). (D) Median per-gene AUC across tumors. Individual genes are modestly myeloid-specific, so scores represent programs in mixed spots and not cell-type calls. (E) Within-patient Spearman* ρ *(95% patient-cluster bootstrap CI) between three myeloid predictors (abundance; spatial coherence of the inflammatory-minus-remodeling contrast defined by Moran’s I among the top 30% of myeloid spots; tumor–myeloid contact) and four fragmentation measures, oriented so that positive is the predicted direction, adjusted for tumor fraction and depth. The coherence predictor used the initial four-gene inflammatory set, whereas* Fig. 1C*-D uses the revised seven-gene set (Section 4.5). (F) Simulated power of this within-patient design given the actual patient and section structure (best case). Shaded band, observed pooled |*ρ*|. (G) Program scores per section (z within cohort), with columns ordered by hierarchical clustering of the five scores. **Statistics**: E uses within-patient partial Spearman, with 95% patient-cluster bootstrap CIs (1,000 resamples) and Holm correction over 12 pairs (10 patients, 23 sections). C and D show medians across 20 tumors. F is simulated power (400 datasets per* ρ).

## 2. RESULTS

### 2.1. Human GBM varies in tumor architecture and myeloid programs

We first examined whether the spatial organization of myeloid transcriptional states was associated with tumor architecture in two public spatial transcriptomic datasets derived from patients with GBM. For this, we analyzed two public Visium cohorts of GBM: 22 sections deposited from 9 patients, with 21 analyzed after QC (Cohort 1, GSE318562 [37]), and 13 sections from 5 patients (Cohort 2, GSE237183 [38]) (Fig. 1B). We identified tumor-enriched domains from spatially smoothed tumor-enrichment scores and quantified them using connected-component analysis with an adaptive Visium spot-neighbor graph. This gave four architecture metrics: fragmentation (one minus the fraction of accepted tumor-enriched spots in the largest connected domain), the number of separate domains per 100 tumor spots, boundary exposure (the fraction of neighbor edges from tumor spots to non-tumor spots, where higher values mean more irregular or externally exposed boundaries), and the distance of satellite domains from the largest domain.

Architecture varied widely, even within the same tumor. In patient ZH1019, an infiltrating section had one large tumor domain (fragmentation 0.13), whereas the contrast-enhancing section from the same tumor was more fragmented (0.62). In patient B186, two sections differed in fragmentation from 0.11 to 0.73, though the latter had a small tumor mask (Fig. 1B). These examples are the widest within-patient ranges in each cohort. To characterize myeloid programs, we scored five gene sets: pan-myeloid, remodeling-associated, lipid-associated, inflammatory and a mesenchymal-like program as a tumor state control. In an independent single cell RNA sequencing dataset (GSE278450; 20 tumors), the pan-myeloid, remodeling and lipid-associated scores were strongly enriched in myeloid cells (median AUC 0.997, 0.988 and 0.984). The mesenchymal-like score was not myeloid-specific (0.46), consistent with a mixed source from tumor and stromal cells (Fig. 1C, D). Individual genes were only modestly specific, and so we interpret these program scores in mixed spots rather than as cell-type-specific calls. The inflammatory score was also myeloid-enriched (0.88).

We next tested, within patients, whether myeloid abundance, the spatial coherence of the inflammatory-versus-remodeling contrast, or tumor-myeloid contact were associated with each architecture metric. We quantified the inflammatory-versus-remodeling transcriptional contrast among myeloid-enriched spots within each sample using Moran’s I. Higher values indicate that myeloid spots sharing a similar inflammatory or remodeling state cluster near one another into larger, more homogeneous local regions. Lower values indicate that neighboring myeloid spots have dissimilar, more intermixed states. This gave 12 predictor-metric pairs, adjusted for tumor fraction and sequencing depth. No pair was significant after Holm correction (smallest unadjusted pooled P = 0.21), the estimates varied in sign between cohorts and metrics, and confidence intervals were wide (Fig. 1E) across all metrics. Further simulations showed that the combined design (10 patients, 23 sections) had 80% power only for true within-patient correlations of ρ ≳ 0.75, well above every observed estimate (Fig. 1F).

We next examined the molecular transcriptional programs across the tumor slices from both spatial transcriptomic datasets. Across sections, program scores varied widely, and in Cohort 1, where protocol is nested within the patient, the variation appeared to follow patient and sample-preparation protocol (Fig. 1G). Descriptive within-patient correlations between program scores and fragmentation were small and differed in sign between cohorts for four of five programs. Together, these cohorts show that tumor architecture and myeloid programs both vary widely across and within patients (Fig. 1B, G), and that program scores track myeloid cells in independent single-cell data (Fig. 1C-D). However, because only 10 patients contributed two or more sections, the design had 80% power only for |ρ| ≥ 0.75, so it could neither detect nor exclude a moderate association (Fig. 1E-F). Since clinical-derived data could not resolve the effects of myeloid abundance and activation state on tumor architecture, we used controlled in vitro models to test each variable separately: myeloid abundance (Fig. 2) and myeloid activation state (Fig. 3).

**Figure 2:**
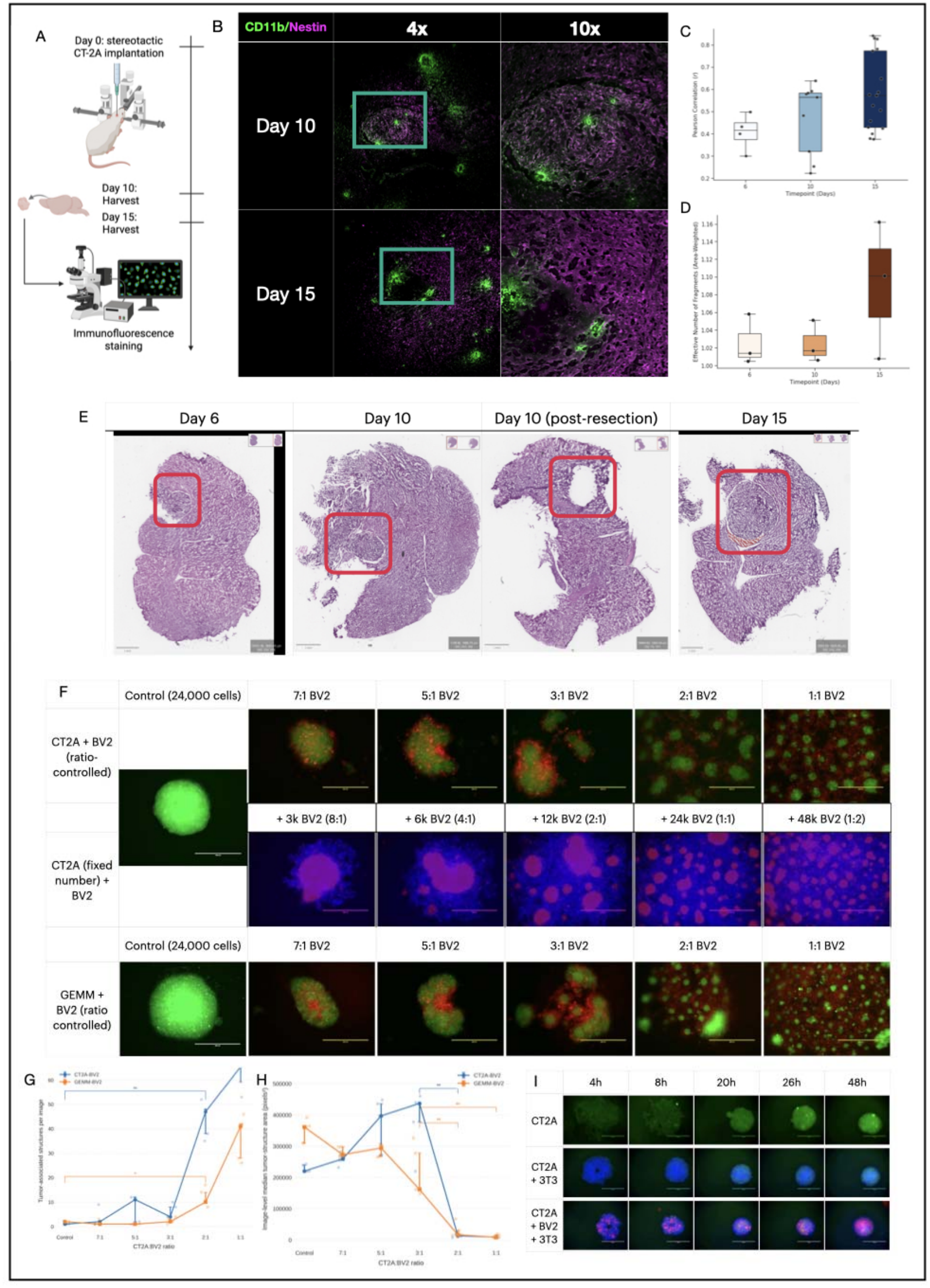
Myeloid abundance fragments glioma spheroids, and myeloid–tumor overlap increases with fragmentation in vivo. (A) Timeline for orthotopic CT2A implantation, tissue collection at days 6, 10 and 15, and multiplexed immunofluorescence. *(B) Representative CT2A tumor sections stained for CD11b (myeloid cells, green) and Nestin (tumor regions, magenta) at days 6, 10 and 15; insets show higher-magnification regions. (C) Pearson correlation between CD11b and Nestin signal at days 6, 10 and 15 on a per-field basis from each sampled timepoint (n=4, 9 and 17 for d6, d10 and d15 respectively). (D) Area-weighted effective number of fragments of the Nestin-positive mask at days 6, 10 and 15 on a per-mouse basis (n=2 mice at day 6 and n=3 mice at days 10 or 15). (E) H&E-stained whole coronal sections at each time point; red boxes mark the tumor region. The third row shows a section at day 10 from which the tumor mass was removed before staining and imaging. (F) Top: CT2A cells (green) co-seeded with increasing proportions of BV2 cells (red) at constant total cell input. Middle: CT2A cells (green) at a fixed number (24,000) with BV2 cells (red) added (3,000-48,000; tumor:BV2 8:1 to 1:2), so total cell number rises with BV2 proportion. Bottom: GEMM tumor cells (green) with BV2 cells (red) at constant total cell input. (G) Number of tumor-associated structures per image and (H) image-level median tumor structure area across tumor:BV2 ratios. Lines show group medians, error bars show interquartile ranges, and points show individual images (n = 5 images per condition). (I) Time course of 1:1 co-seeded cultures imaged at 4-48 h: CT2A alone, CT2A with NIH 3T3 fibroblasts, and CT2A with BV2 and 3T3 at 1:1:1. Tumor cells, green; BV2, red; 3T3, blue. Scale bars: 400 µm. Images are contrast-adjusted per channel for display. **Statistics:** G-H use an asymptotic two-sided Mann-Whitney test against tumor-only control (n = 5 images per condition from 3 independent experiments), with no multiplicity correction*.

**Figure 3:**
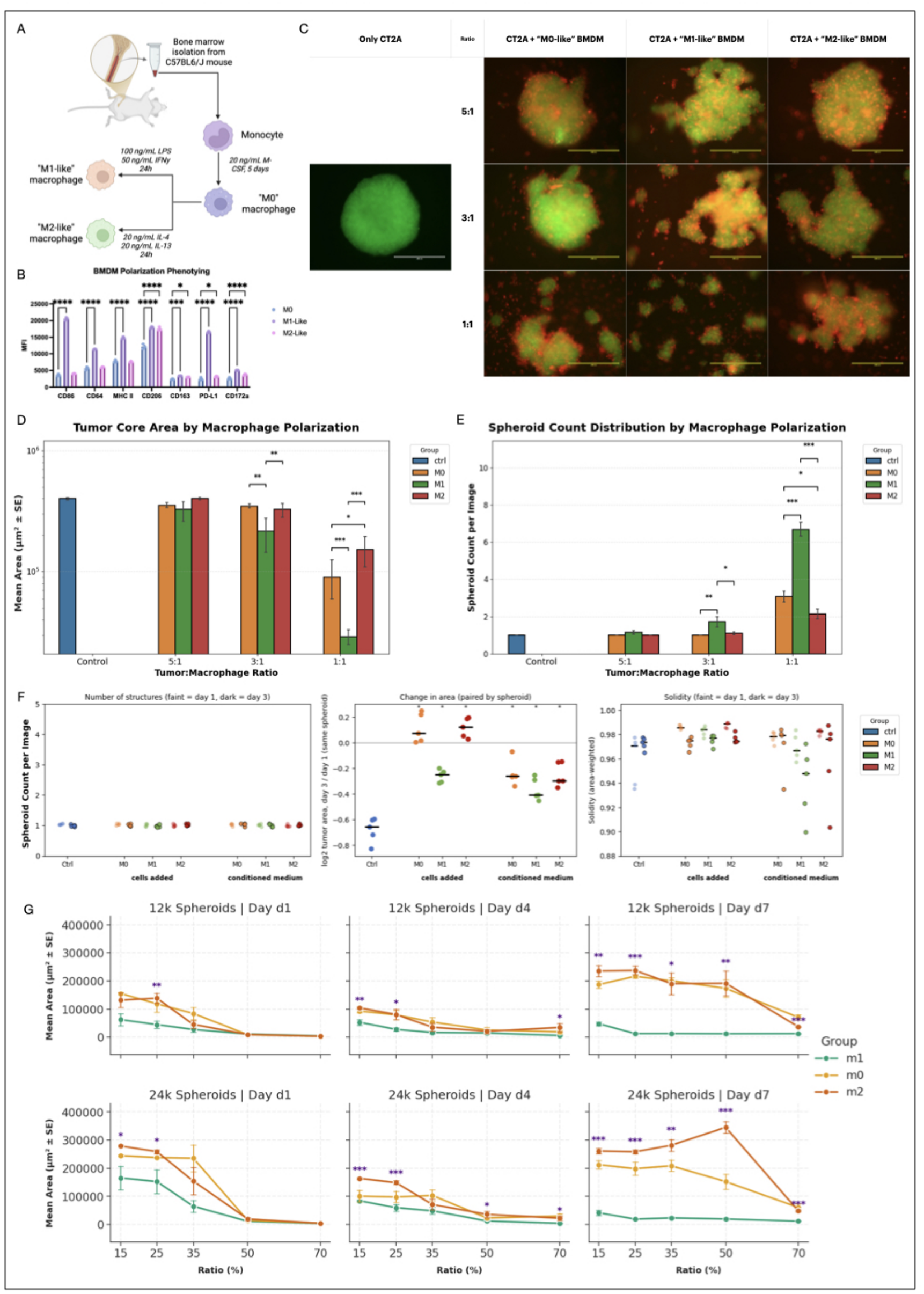
Macrophage activation state determines tumor connectedness and fragmentation. (A) Schematic of murine bone marrow-derived macrophage isolation, macrophage differentiation, and polarization towards M0-like, M1-like, and M2-like states. *(B) Flow cytometric characterization of polarization-associated surface markers, including CD86, CD64, MHC II, CD206, CD163, PD-L1, and CD172a. Bars show the mean +/- SEM, asterisks show significance after pairwise t-tests. (C) Representative CT2A spheroids cultured alone or with M0-like, M1-like, or M2-like BMDMs at 5:1, 3:1, and 1:1 tumor-to-macrophage ratios. Tumor cells are shown in green and macrophages in red. Scale bars = 400* μ*m. (D) Mean tumor structure area per image across macrophage polarization states and tumor-to-macrophage ratios. (E) Tumor-associated structure count per image across the same conditions. At matched macrophage abundance, M1-like conditions promoted smaller, more numerous tumor-associated structures, whereas M2-like conditions preserved larger, connected structures. Within each ratio, we compared groups by one-way ANOVA followed by Tukey’s honestly significant difference test. (F) CT2A spheroids were formed for 24h and then received fresh medium (control), BMDM-conditioned medium, or M0-, M1- or M2-like BMDMs. Left: tumor-associated structures per spheroid at day 1 (faint) and day 3 (dark). Middle: log change in tumor area between day 1 and day 3 for each spheroid (images paired by spheroid). Right: area-weighted solidity. Points are individual spheroids (n = 5 per condition; one experiment) and bars are medians. (G) Spheroids of either 12k or 24k total cells, with macrophage fraction varying from 15 to 70% (along x-axis) show varying areas of resultant structures (in square microns, on y axis, bars show mean and SEM). These are plotted at the day 1, 4 and 7 time points. **Statistics:** B, pairwise t-tests (n = 3 BMDM preparations). D-E, one-way ANOVA with Tukey’s HSD within each ratio (n = 7 spheroids per group). F, Mann-Whitney against control, n = 5 spheroids per condition. G, pairwise t-tests between M1 and M2 groups with stars indicating the degree of statistical significance*.

### 2.2. Myeloid infiltration accompanies architectural disruption in orthotopic glioblastoma, and myeloid abundance promotes tumor fragmentation *in vitro*

To ask whether myeloid accumulation accompanies changes in tumor architecture in vivo, we established orthotopic CT2A tumors in 8-week-old female C57BL/6J mice and collected them at days 6, 10 and 15 (n = 3 mice per time point; Fig. 2A; whole-section H&E in Fig. 2E). Multiplexed immunofluorescence identified CD11b-positive myeloid cells within and around Nestin-positive tumor regions at all time points (Fig. 2B). CD11b-Nestin colocalization increased from a mean Pearson’s r of 0.47 at day 10 to 0.58 at day 15 (Fig. 2C), and the area-weighted effective number of Nestin-positive fragments, close to 1 at days 6 and 10, rose at day 15 to 1.09 (Fig. 2D). These *in vivo* data are correlative: myeloid-tumor overlap and tumor fragmentation increased together during growth, which motivated the controlled experiments below.

We next asked whether increasing the proportion of myeloid cells is enough to change tumor organization in a controlled 3D system. We co-seeded CT2A cells, or cells from a genetically engineered mouse model (GEMM; PDGFB, Ptenfl/fl, Trp53fl/fl) [39,40], with increasing proportions of BV2 microglial cells at constant total cell input. This models a fixed myeloid abundance at seeding, not active recruitment or local proliferation. We used BV2 cells because microglia are abundant in early GBM lesions [16–18], and tumor:BV2 ratios from 7:1 to 1:1 to span reported myeloid-to-tumor proportions from myeloid-sparse to myeloid-dominant disease [16,41–43]. Tumor-only spheroids were cohesive, whereas increasing BV2 proportion progressively reduced the integrity of the tumor core and produced discrete tumor-associated structures (Fig. 2F). The same progression, from a single mass with satellites to many discrete structures, appeared at similar tumor:BV2 ratios when BV2 cells were added to a fixed number of CT2A cells (Fig. 2F, middle), showing that fragmentation increases with myeloid proportion independently of tumor cell number. BMDM-conditioned medium (M0-, M1- or M2-like; 1:1 with fresh medium) added at seeding did not produce fragmentation either (Supplementary Fig. 1A), consistent with a contact-dependent process.

Quantification showed more tumor-associated structures per image as BV2 increased, in both CT2A and GEMM cultures (Fig. 2G). In CT2A–BV2 cultures, structure number was higher than in tumor-only controls at 2:1 (P = 0.0075) and 1:1 (P = 0.0297); in GEMM–BV2 cultures it was higher at 2:1 (P = 0.0107) and 1:1 (P = 0.0109) (n = 5 images per condition). The median structure area did not fall steadily. In CT2A cultures it rose from the control to 3:1 and then dropped sharply at 2:1, and in GEMM cultures it was lower at 2:1 and 1:1 than at 3:1 (Fig. 2H). This means that an architectural change from cohesive spheroids to several dispersed structures occurred between the 3:1 and 2:1 ratios in both models.

Since the cultures were seeded as mixtures, these experiments show that myeloid cells present during aggregation disrupt tumor spheroid organization. To test whether any additional cell type could produce this effect, we followed 1:1 co-seeded cultures for 48 h (Fig. 2I). NIH 3T3 fibroblasts served as a non-myeloid mesenchymal control. CT2A cells alone compacted into a round spheroid by 20 h; CT2A-3T3 co-cultures were compact by 4 h and remained so. Adding 3T3 cells to CT2A-BV2 cultures yielded a single compact spheroid at 20-48 h. Fibroblasts therefore did not reproduce the BV2 effect and restored compaction when added to BV2-containing cultures. Pretreating BV2 cells with an actin polymerization inhibitor (latrunculin A), a FAK inhibitor (Y-15) or a YAP/TAZ inhibitor (verteporfin) before co-seeding reduced tumor structure number and increased tumor-associated area at the 1:1 ratio, with the lower dose of Y-15 as the exception (Supplementary Fig. 3). This is consistent with a role for macrophage cytoskeletal and adhesion-associated signaling in fragmentation.

### 2.3. Macrophage activation state determines whether tumors stay connected or fragment

Having shown that BV2 presence during aggregation disrupts tumor spheroids, we next asked whether activation state within the peripherally recruited macrophage lineage (the dominant myeloid population in advanced, recurrent GBM [17,18]) further shapes this process. We used primary bone marrow-derived macrophages (BMDMs) rather than BV2 cells for these experiments because BMDMs are a standard primary model for cytokine polarization [44]. Bone marrow-derived macrophages (BMDMs) were polarized towards M1-like or M2-like states, with unpolarized M0-like macrophages included as a control (Fig. 3A). We confirmed differential polarization using surface markers associated with inflammatory (CD86, CD64, MHC II) and alternative/remodeling (CD206, CD163) activation programs (Fig. 3B). M1-like BMDMs showed significantly higher inflammatory markers than M0-like and M2-like conditions. M2-like BMDMs showed a relative elevation of CD206 but not CD163 compared with M0-like controls, consistent with partial rather than complete convergence on a canonical M2 phenotype. This partial convergence is a recognized feature of cytokine-based ex vivo polarization protocols [45]; we therefore refer to these states as M1-like and M2-like and compare their effects on tumor architecture directly.

We then co-cultured CT2A spheroids with M0-like, M1-like, or M2-like BMDMs at matched tumor:macrophage ratios. Despite identical macrophage input, macrophage activation state generated distinct tumor architectures (Fig. 3C). M0-like macrophages produced an intermediate phenotype at 1:1. In contrast, M1-like macrophages were associated with a progressive loss of tumor-core integrity and increased formation of detached tumor fragments. M2-like macrophages more frequently retained larger connected tumor domains, although these structures remained capable of peripheral remodeling.

Quantification of tumor-structure number demonstrated a macrophage-state-dependent effect at intermediate and high macrophage abundance (Fig. 3E). At the 3:1 tumor:macrophage ratio, M1-like conditions generated more discrete tumor structures than both M0-like and M2-like conditions, whereas M0-like and M2-like conditions did not differ significantly. At the 1:1 ratio, structure number differed across all polarization states: M1-like macrophages generated more structures than M0-like macrophages (P<0.0001) and M2-like macrophages (P<0.0001), while M0-like conditions also produced more structures than M2-like conditions (P=0.0122). No significant differences in structure number were observed among macrophage states at the 5:1 ratio.

The tumor-structure area showed the complementary pattern (Fig. 3D). At the 3:1 ratio, M1-like macrophages reduced tumor-structure area relative to M0-like and M2-like conditions, whereas M0-like and M2-like conditions did not differ. At the 1:1 ratio, tumor-structure area differed across all macrophage states: M1-like conditions yielded smaller tumor structures than M0-like and M2-like conditions, while M2-like macrophages preserved larger tumor structures than M0-like macrophages. Time-course analysis of co-seeded spheroids of 12k and 24k total cells at days 1, 4 and 7 showed that these trends were maintained, with M1-M2 differences becoming more pronounced in the 24k group at day 7 (Fig. 3G).

To ask whether the disassembly of a tumor mass requires myeloid cells to be present during aggregation, we formed CT2A spheroids for 24 h and then added M0-, M1- or M2-like BMDMs (at 1:1), BMDM-conditioned medium, or fresh medium (control). Spheroids remained single large structures at days 1 and 3 in every condition (n = 5; Fig. 3F), whereas the same cell types present at seeding produced numerous structures per image (Fig. 3C-E). Control spheroids contracted by a median of 36.5% between days 1 and 3; spheroids with added cells showed smaller changes (M0 +5.1%, M1 -15.8%, M2 +8.8%), as did those with conditioned medium (M0 -16.6%, M1 -24.6%, M2 -18.6%). Adding myeloid cells or their conditioned medium therefore did not erode established spheroids. This extends to GBM the finding that macrophages act on forming but not established spheroids [9]. We next asked whether these state-dependent architectures persisted in a three-dimensional matrix.

### 2.4. Macrophage state is associated with distinct patterns of 3D tumor spread

To test whether macrophage state-dependent architectures persisted in a three-dimensional matrix, we used a dual-crosslinked collagen I-MeHA hydrogel (Fig. 4A), in which collagen I provides a fibrillar network that cells can remodel and migrate along (Fig. 4B) and MeHA allows photocrosslinking. Oscillatory rheology of acellular gels (Supplementary Fig. 2) showed that collagen I alone and the dual-crosslinked gel behaved as viscoelastic solids at 37 °C (G′ > G″). Crosslinking increased the storage modulus ∼3.3-fold, from 78 ± 20 to 259 ± 108 Pa (mean ± SD, n = 3 gels per condition; P = 0.026, Welch’s t-test on log-transformed values), corresponding to approximate Young’s moduli of 0.23 and 0.78 kPa (E ≈ 3G′), with a similar mean loss tangent (tan δ ≈ 0.13). These values lie in the lower range reported for brain tissue [23,24,29]. Rheology was acellular and a single crosslinked formulation was used for all cell experiments. In addition, scanning electron micrographs were taken for representative gel sections (Fig. 4B).

**Figure 4:**
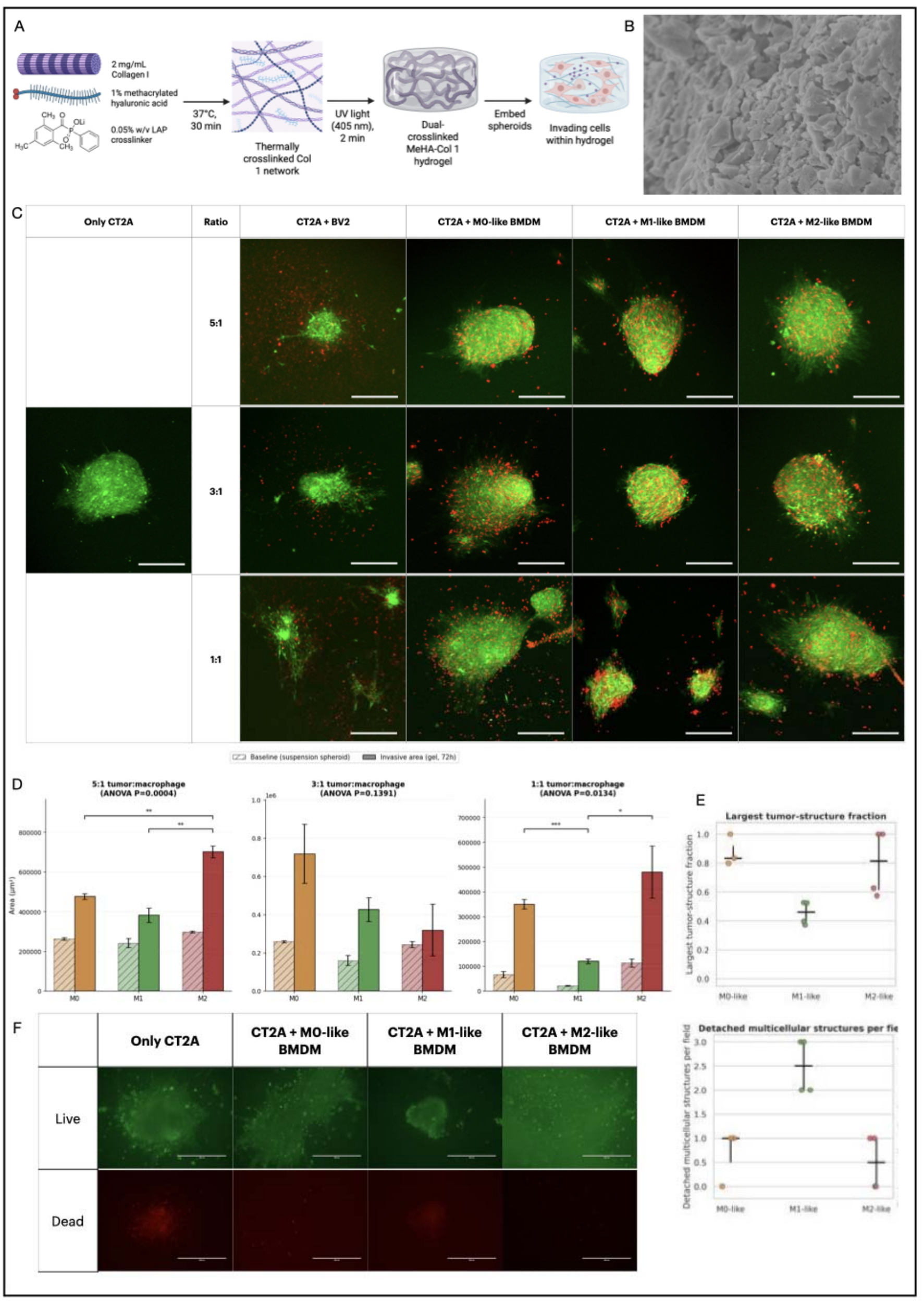
Macrophage state is associated with distinct patterns of tumor spread in a collagen I-MeHA hydrogel. (A) Formation of dual-crosslinked collagen I-methacrylated hyaluronic acid (MeHA) composite hydrogels. We prepared collagen I (2 mg/mL) with 1% *MeHA and 0.05% lithium phenyl-2,4,6-trimethylbenzoylphosphinate (LAP), thermally polymerized for 30 minutes at 37°C, then photocrosslinked with 405-nm light for 2 minutes. (B) Scanning electron micrograph of a representative gel performed on a Hitachi S-4700 at 5 kV. (C) Representative maximum-intensity z-projections of CT2A spheroids alone or co-cultured with BV2 cells or M0-like, M1-like, or M2-like BMDMs at 5:1, 3:1, and 1:1 tumor-to-myeloid ratios after 72 hours in dual-crosslinked collagen I-MeHA hydrogels. Tumor cells are shown in green and myeloid cells in red. (D) Baseline (suspension spheroid) and 72-hour tumor-occupied area (hereafter invasive area), measured directly from calibrated images (0.743 µm²/px² baseline, 1.544 µm²/px² invasive; n=3-4 spheroids per condition) across M0-like, M1-like, and M2-like co-cultures at each tumor:macrophage ratio. We compared groups separately within each ratio using one-way ANOVA followed by pairwise t-tests on the invasive-area measurements (brackets; overall ANOVA P-value shown per panel). (E) Architectural readouts at the 1:1 tumor-to-myeloid ratio, including largest tumor structure fraction and detached multicellular tumor structures per image field (n=3 each). (F) Live-dead staining on invaded 1:1 spheroids at day 4 conducted using calcein AM and propidium iodide. Green shows live (calcein+) and red shows dead (propidium iodide+) cells within the invaded mass. **Statistics:** D uses one-way ANOVA within each ratio followed by pairwise t-tests without correction (n = 3-4 spheroids per condition). E, n=3. F, n=5. Error bars show mean +/- SEM*.

We embedded the spheroid conditions (CT2A alone; CT2A with BV2; CT2A with M0-, M1-, or M2-like BMDMs) in the hydrogel and imaged them after 72 h to quantify tumor spread, connectedness, and detached multicellular structures (Fig. 4C-E). At 1:1, macrophage state was associated with visibly distinct modes of tumor spread through the three-dimensional matrix (Fig. 4C). In polarized BMDM cultures, M1-like macrophages were associated with dispersed tumor outgrowth, reduced continuity of the primary tumor structure, and formation of detached multicellular tumor islands. In contrast, M2-like macrophages were associated with larger connected tumor structures and peripheral protrusive extensions.

To quantify tumor spread, we measured absolute invasive area directly from calibrated baseline (suspension) and 72-hour (gel) images, rather than normalizing outgrowth to each spheroid’s own starting size, since starting size is itself a macrophage-polarization-dependent quantity (Fig. 3D and 4D; M1-like spheroids begin substantially smaller than M2-like spheroids at matched ratios). At the 5:1 tumor:macrophage ratio, macrophage polarization state significantly affected absolute invasive area (one-way ANOVA, F=28.32, P=0.0004, Fig. 4D): M2-like co-cultures reached a significantly greater invasive area than both M0-like (P=0.0024) and M1-like (P=0.0013) conditions, which did not differ significantly from one another (P=0.0857). At the 1:1 ratio, polarization state again significantly affected invasive area (F=7.76, P=0.0134): M1-like co-cultures showed significantly less invasive area than both M0-like (P=0.0001) and M2-like (P=0.0144) conditions, which were themselves statistically indistinguishable (P=0.3517). We did not observe this pattern at the intermediate 3:1 ratio (F=2.79, P=0.1391).

However, total tumor spread alone did not capture distinct invasion modes across polarization states. At the 1:1 tumor:macrophage ratio, M1-like macrophage conditions showed reduced largest-structure fractions and more detached multicellular structures than M0-like and M2-like conditions. Meanwhile, M2-like conditions retained connectedness comparable to M0-like and greater than M1-like conditions (Fig. 4E; n = 3 fields per condition).

Live-dead staining of invaded 1:1 gels at day 4 (2 µM calcein AM, 1 µM propidium iodide) showed the most live and fewest dead cells in M0- and M2-like cultures, and the fewest live and most dead cells in M1-like and tumor-only cultures (Fig. 4F, n = 5). Since tumor-only gels also showed high death, this pattern cannot be attributed to M1-like macrophages specifically. Together with the fragmentation data in Fig. 3, these results show that fragmentation and invasive area are dissociable, macrophage-state-associated features of tumor-myeloid co-culture: a tumor mass can fragment extensively while occupying less area (M1-like), or remain largely cohesive while occupying more area (M2-like).

### 2.5. Drug perturbation reshapes tumor structure morphology in a macrophage-state-dependent manner

To ask whether established tumor–macrophage architectures can be perturbed, we treated embedded cultures of CT2A cells alone or with M0-, M1-, or M2-like BMDMs (1:1) with doxorubicin, a cytotoxic agent, or the STING agonist STG-982, which activates innate immune signaling in macrophages. We chose these agents because they act through different routes: doxorubicin acts directly on cells, whereas STING agonism acts primarily through innate immune signaling, so CT2A alone served as the no-macrophage control for each. Doses were selected to span the range that changed morphology without eliminating structures in pilot experiments. CT2A cells alone showed no significant cytokine induction and no change in viability with the STING agonist. Gels were embedded 24 h before dosing, with 4-6 wells per dose. We imaged by phase contrast (Fig. 5A) and measured area-weighted solidity at days 0, 1 and 3 (area divided by convex-hull area; low values indicate protrusions or gaps) and circularity of tumor-associated structures. Since phase contrast does not separate tumor cells from macrophages, “structure” includes both.

**Figure 5:**
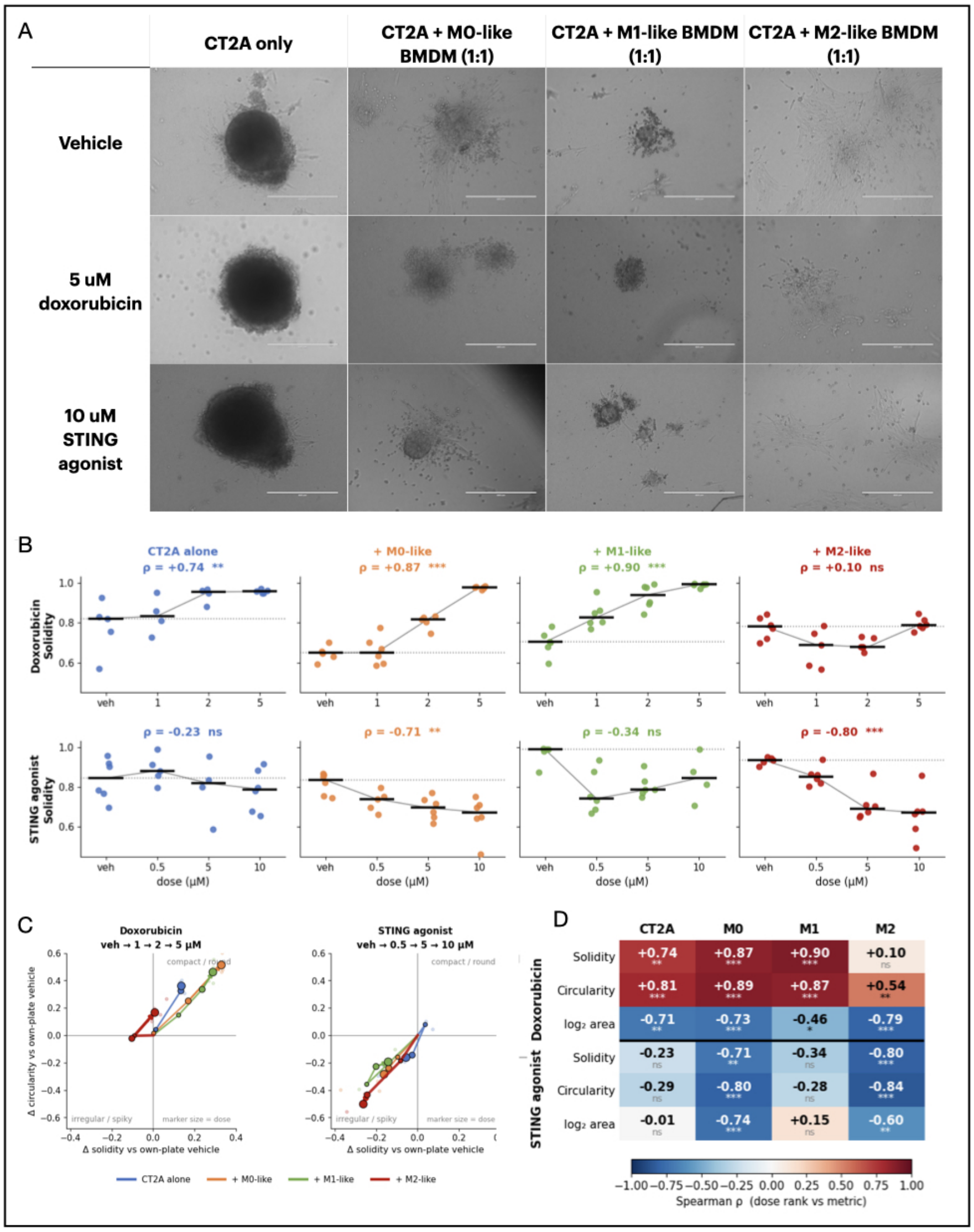
Drug responses of established tumor–macrophage structures depend on macrophage state. (A) Representative phase-contrast images at day 3 for CT2A alone and CT2A with M0-, M1- or M2-like BMDMs (1:1) in Collagen I-MeHA gels treated with vehicle or the highest dose of doxorubicin (5 µM) or STING agonist (STG-982, 10 µM). Wells were chosen as those closest to the group median solidity. Scale bar, 400 µm = 460 px. (B) Area-weighted solidity of tumor-associated structures per well across doxorubicin (vehicle, 1, 2, 5 µM) and STING agonist (vehicle, 0.5, 5, 10 µM) doses. Points are wells, bars are medians, *diamonds are experiment medians, and dotted lines are the own-plate vehicle median. Images taken on day 3.* ρ *is the Spearman correlation of dose rank with solidity, ranked and permuted within experiment, with Holm correction over the four conditions per drug. (C) Change in median solidity and circularity from each plate’s own vehicle. (D) Dose-trend* ρ *for solidity, circularity and log□ total structure area. Structure area is measured from phase-contrast images and includes tumor and macrophages. Structures touching the image border (frequent in M2-like cultures at day 3) have truncated area and perimeter. **Statistics:** n=4-6 wells per dose from 3 independent experiments, stars indicate significance on a logarithmic scale, wells within an experiment are not independent*.

Doxorubicin, a cytotoxic agent that can act on both tumor cells and macrophages, made structures more compact in CT2A alone and with M0- or M1-like macrophages, whereas M2-like cultures showed no change in solidity (Fig. 5B). Total structure area decreased with doxorubicin dose in every condition, including M2-like (Fig. 5D), so M2-like cultures were responsive by this measure even though solidity did not change. M2-like structures frequently touch the image border because of their large extent, which truncates area and perimeter and may contribute to the lack of change in solidity.

STING agonist treatment had little detectable effect on structure morphology without macrophages. In CT2A alone, neither solidity nor circularity changed significantly with dose, and total structure area was flat, although wells within a dose were variable, so a small tumor-intrinsic effect cannot be excluded. In M0-like and M2-like co-cultures, higher doses produced structures that were less compact, less circular and smaller (Fig. 5B-D). The response was dependent on dose in a non-linear manner: it was largest at 5 and 10 µM, with 0.5 µM giving a partial shift in solidity in M2-like cultures and little change in area. M1-like cultures showed no consistent dose trend.

Taken together, these data show that macrophage presence and state change how tumor structures respond to two mechanistically distinct perturbations, and that the direction and extent of the response depends on the drug. Doxorubicin compacted structures in every condition except M2-like, in which solidity did not change but circularity rose modestly (ρ = +0.54; Fig. 5D). The STING agonist had no detectable effect on morphology in tumor cells alone but made M0- and M2-like cultures less compact and smaller.In shape space, the two drugs moved the structures in opposite directions (Fig. 5C), and the M2-like cultures were most separated from the others by doxorubicin and among the most responsive to STING.

This fits the broader observation in this study that size and shape can change independently (Figs. 3-4), and it shows that the compactness of established tumor-macrophage structures can be shifted by perturbation in a macrophage-state-dependent manner. These data establish architecture as a perturbable output whose response is modified by macrophages, and provide a plate-based assay to test mechanism.

### 2.6. Myeloid-mediated weakening of tumor cohesion is sufficient to reproduce fragmentation in two cell-adhesion models

To ask whether local weakening of tumor-tumor cohesion by myeloid cells could account for the patterns above, we used two minimal lattice models (Fig. 6A; Supplementary Fig. 4A). In both, each myeloid cell locally weakens tumor-tumor cohesion by an amount set by a parameter η, without altering cohesion elsewhere, and both start from randomized mixed CT2A-BV2 aggregates at 3:1, 2:1 and 1:1. η is defined separately in each model, so values are not interchangeable between models. The models differ in how cells are represented (Table 1).

**Figure 6:**
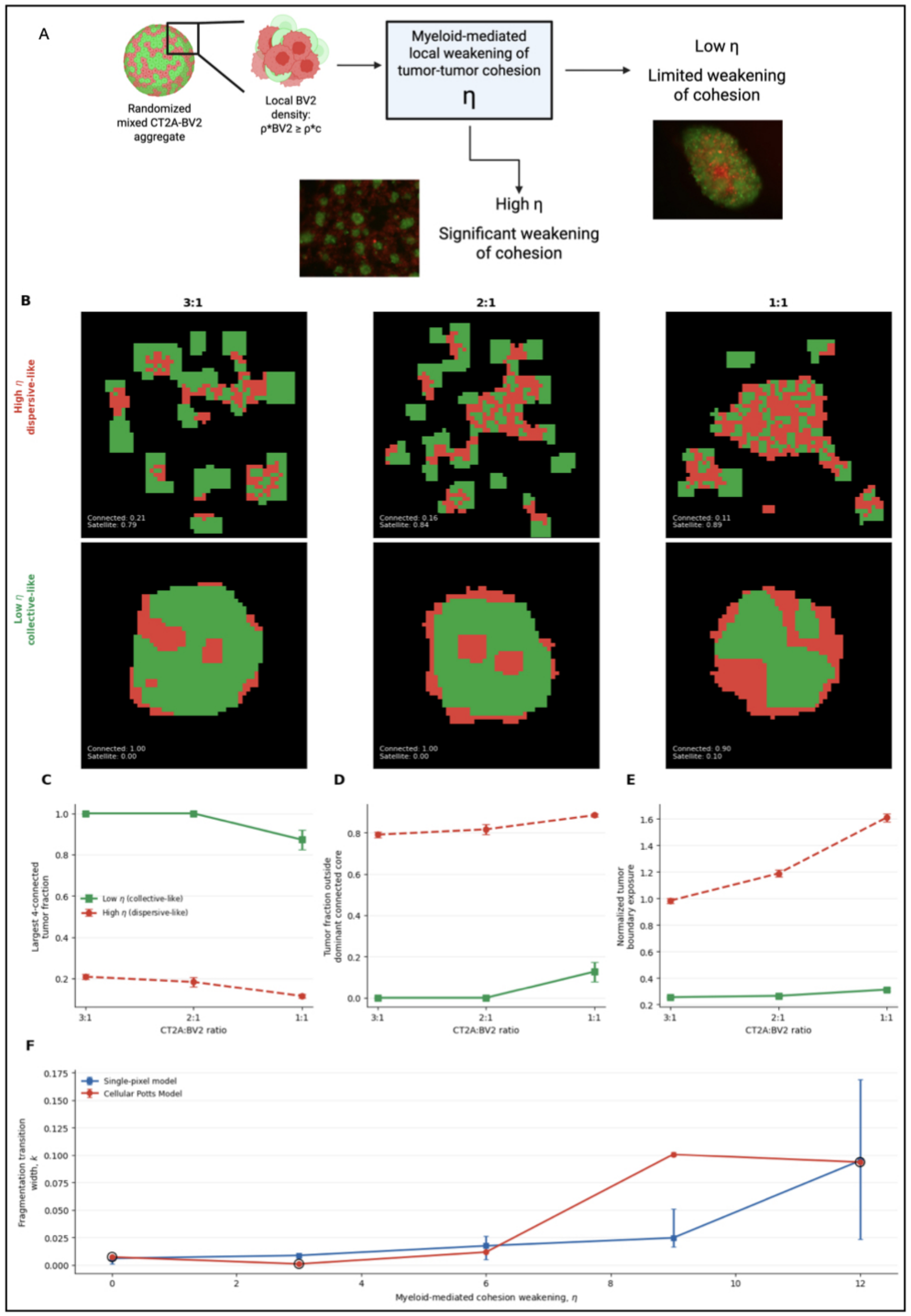
Local weakening of tumor cohesion reproduces fragmentation in two lattice models. (A) Schematic of the computational cell-adhesion framework. We modeled local myeloid activity as a reduction in effective tumor-tumor cohesion, represented by an order *parameter* η*. Low* η *produces a small amount of cohesion weakening leading to cohesive tumor architecture, whereas high* η *produces significant cohesion weakening and boundary disruption. (B) Representative end-stage architectures from a Cellular Potts Model, in which tumor and myeloid cells occupy multiple lattice pixels and cell compactness is governed by an explicit area constraint rather than pairwise adhesion energetics alone, at 3:1, 2:1, and 1:1 CT2A:BV2 ratios under low- and high-*η *conditions. Tumor cells are shown in green and myeloid cells in red to match depictions in other figures. Low* η *produces compact, rounded, largely connected tumor masses; high* η *produces multiple smaller, independently rounded tumor fragments dispersed across the simulated field. (C) Largest connected tumor fraction, (D) tumor fraction outside the dominant connected core, and (E) normalized tumor boundary exposure, quantified across end-stage Cellular Potts Model snapshots (n=10 paired simulations per condition, initiated from matched randomized aggregates). Lines indicate the mean, and error bars indicate SEM. (F) Fitted fragmentation transition width (k) across* η*, compared between the Cellular Potts Model and an independent single-pixel adhesion model (Supplementary* Fig. 5B*). Open circles indicate* η *values at which the bootstrap confidence interval for the fitted width collapsed to near-zero, reflecting a fit constrained near the lower bound of the logistic model rather than a precisely resolved width estimate. **Statistics:** No hypothesis tests. F: bootstrap 95% CIs, 1,000 resamples (single-pixel) and 500 resamples (CPM)*.

**Table 1:** Comparison of the single-pixel and Cellular Potts models. These models were used to simulate the empirical abundance and polarization results in Figs. 2-3.

| **Parameter** | **Single-pixel model (SPM)** | **Cellular Potts Model (CPM)** |
|---|---|---|
| Cell representation | One lattice site is one cell | Each cell occupies multiple sites |
| Cell shape | None | Target-area constraint, λ(A − A<sub>0</sub>)<sup>2</sup>, A<sub>0</sub> = 7 sites, λ = 0.4 |
| What η changes | Tumor–tumor adhesion where local myeloid density ≥ ρ_c | Tumor–tumor adhesion and the area constraint where local myeloid density ≥ 0.20 |
| Cell number and area | Conserved | Conserved; sites can change ownership between cells and medium |
| Dynamics and lattice | Monte Carlo, 10□ steps; 32×32 lattice | Monte Carlo, ~1.1×10<sup>6</sup> copy attempts; 56×56 lattice |
| Replicates | n = 10 paired low- and high-η | n = 10 paired low- and high-η |
|  | runs | runs |
| Location in paper | Supp. Figs. 4, 5A-C | Fig. 6B-F |

In both models, increasing η reduced the largest connected tumor fraction, increased the tumor fraction outside the dominant core, and increased boundary exposure. The models differed in where along the increase in myeloid abundance the event of fragmentation occurred: in the single-pixel model, high η fragmented tumors at 2:1 and 1:1 while 3:1 stayed largely connected (Supplementary Fig. 4B-C), whereas in the CPM high η already fragmented tumors at 3:1 (Fig. 6B-C). In both, increasing η broadened the fragmentation transition from a sharp, percolation-like threshold to a graded decline (Fig. 6F; Supplementary Fig. 5). The models therefore agree on the general effect of weakening cohesion, with different patterns at individual ratios.

We quantified tumor connectedness using four-neighbor connected component analysis, where only directly adjacent lattice sites, not diagonal sites, were considered physically contiguous. In the single-pixel model, these effects were larger at higher BV2 abundance (Supplementary Fig. 4C-E); in the CPM, high η fragmented tumors already at 3:1 (Fig. 6B-C). To further characterize this transition, we expanded the simulated abundance range and found that increasing η progressively broadened the fragmentation transition from a sharp, percolation-like threshold into a graded decline across the full sampled abundance range, with transition width increasing monotonically with η (Supplementary Fig. 5). A matched null analysis confirmed that randomly placed, pre-dynamics aggregates reproduced the theoretically expected percolation threshold, validating the connected-component measurement framework (Supplementary Fig. 5C).

To link η to the polarization experiments (Fig. 3), we inverted the CPM η-largest-connected-fraction relationship against the experimentally observed largest-connected fraction for each condition at 1:1 (Supplementary Table 1). The fitted η for M1-like (6.37, 95% CI 5.36-7.29) and M2-like (3.40, 0.98-4.31) BMDMs did not overlap, consistent with M1-like macrophages behaving as a higher-η, more cohesion-disruptive state. M0-like macrophages (5.09, 4.24-6.21) were not distinguishable from either. BV2 microglia (7.72, 6.70-8.84) fragmented comparably to M1-like BMDMs and more than M0- or M2-like BMDMs. BV2 is an immortalized line with uncharacterized activation state and BMDMs are monocyte-derived, so lineage, immortalization, and baseline activation may each contribute. Only the 1:1 ratio is informative; η at 5:1 and 3:1 sits near the lower bound for all conditions.

Together, the two models show that local, myeloid-mediated weakening of tumor cohesion is sufficient to drive fragmentation that increases with myeloid abundance and η. This reduces the experimental observations to one interpretable control variable (η) and makes testable predictions for perturbations that restore or weaken cohesion. η is phenomenological and not yet determined by measured adhesion or motility parameters; constraining it with specific measurements (e.g., adhesion and motility genes from myeloid scRNA-seq, GSE278450) is a useful next step. Importantly, neither model simulates canonical macrophage polarization in an exact form; η is related to polarization only through the inversion above.

## 3. DISCUSSION

In these *in vitro* systems, myeloid cells shifted the architecture of glioblastoma spread. Tumor-myeloid spheroids showed that myeloid abundance is sufficient to fragment tumor structures and that macrophage state biases the outcome. The collagen I-MeHA hydrogel showed that fragmentation and invasive area are separable in a three-dimensional, brain-range matrix. Minimal computational models showed that local weakening of tumor cohesion is sufficient to reproduce the transition and provided a single parameter (η) onto which macrophage states can be mapped. Orthotopic imaging showed that CD11b-Nestin overlap and tumor fragmentation increased together at later time points, and drug perturbation showed that architecture is a perturbable output whose response depends on macrophage state. Together, these results support viewing GBM invasion as a microenvironment-sensitive architectural process, complementing existing measures of burden or radial spread.

These results raise an important interpretive question: does myeloid-driven fragmentation represent a step towards tumor clearance, or a maladaptive consequence of immune engagement that tumor cells ultimately exploit? Two observations argue against an interpretation based solely on clearance. First, live/dead staining of fragmented, M1-like co-cultures showed no evidence of tumor or myeloid cell death at the Day 1 imaging point using calcein/propidium iodide staining (Supplementary Fig. 1B), indicating that fragmentation reflects early-stage physical separation of viable tumor material rather than cytotoxic elimination. Second, dispersal into small, viable multicellular clusters resembles the cohesive dissemination described in other tumor types [46–48]. Therefore, we suggest that M1-like macrophage engagement can physically disassemble the tumor mass, generating small, viable tumor units rather than accomplishing net tumor elimination [49–51]. Whether these fragments are more or less invasion-competent was not tested directly; the invasive area was lower under M1-like conditions in the hydrogel (Fig. 4D). The balance between clearance and escape likely depends on context.

In human GBM, tumor architecture varied widely across patients and between sections of the same tumor, and the myeloid programs we scored varied as well (Fig. 1B, G). The pan-myeloid, remodeling-associated, lipid-associated and inflammatory scores were enriched in myeloid cells in independent single-cell data, whereas the mesenchymal-like score was not (Fig. 1C, D). In two public Visium cohorts, however, we could neither detect nor exclude an association between tumor fragmentation and myeloid abundance, the spatial coherence of inflammatory-versus-remodeling programs, or tumor–myeloid contact (Fig. 1E). In tissue, myeloid abundance and state vary together with patient, sample preparation, region and sequencing depth. Visium spots also generally mix together various cell types, and Visium scores cannot assign individual cells to macrophage phenotypes. A tumor-intrinsic mesenchymal-like state, which our single-cell analysis shows is not a myeloid program, could plausibly influence both architecture and myeloid content. For these reasons, we regard the human data as motivating rather than validating the question, and we tested it in controlled systems in which abundance and polarization are varied independently. Since architecture and myeloid states vary even within single tumors, we view the in vitro results as defining candidate variables (myeloid abundance and state) and a physical readout (cohesion) to test in patient material, rather than as predictions for individual tumors. Resolving this in patients will require substantially larger cohorts or single-cell-resolution spatial platforms. Such platforms would complement spot-level Visium by resolving cell identity in situ, whereas dissociated single-cell data (such as that used here to validate program scores) provide cell-type resolution but lose spatial context.

Our orthotopic model and spheroid data suggest that myeloid abundance shifts the biophysical organization of a bulk GBM tumor. In orthotopic CT2A tumors, greater CD11b-Nestin overlap was associated with a more fragmented Nestin-positive mass at later time points. In controlled CT2A and GEMM spheroids, increasing BV2 proportion increased tumor fragment number and reduced fragment area, showing that myeloid abundance is sufficient to shift a cohesive tumor mass toward smaller, dispersed structures in vitro. This transition may be especially relevant to GBM, where clinical studies have described infiltrative recurrence as reflecting not only migration of individual cells but also remodeling and separation of larger tumor domains [5,52,53].

Our macrophage polarization experiments show that myeloid abundance alone does not determine tumor behavior, and that polarization state shapes the resulting architecture. At matched tumor-to-macrophage ratios, M1-like macrophages reduced connectedness and tumor domain size relative to M0- and M2-like macrophages, and M1-like and M2-like macrophages produced architecturally distinct phenotypes rather than more or less severe versions of one. These observations do not imply that M1-like macrophages are uniformly anti-tumor or that M2-like macrophages are uniformly pro-tumor; they indicate that distinct myeloid phenotypes can drive different modes of tumor remodeling. The total invasive area alone did not capture these phenotypes. BV2 microglia fragmented tumors comparably to M1-like BMDMs, whereas M0-like BMDMs were intermediate; because BV2 is an immortalized line of uncharacterized activation state and BMDMs are monocyte-derived, we cannot attribute this to lineage versus baseline activation.

Our three-dimensional invasion assays tested whether these architectures persisted in a collagen-HA matrix whose stiffness (G′ ≈ 0.08-0.26 kPa; E ≈ 0.23-0.78 kPa; Supplementary Fig. 2) lies at the lower end of the range reported for brain tissue [23,24,29], providing a brain-range mechanical environment for tumor-myeloid interactions. Myeloid abundance and macrophage phenotype both altered extension through the matrix and the structural organization of tumor outgrowths. M0-like conditions supported broad extension, whereas M1-like conditions were associated with detached tumor structures. M2-like conditions retained connected tumor domains and showed protrusive extensions consistent with cohesive, protrusive invasion. These results show that fragmentation and invasive area are separable outputs of tumor-myeloid interaction.

Treating tumor-macrophage cultures with doxorubicin or a STING agonist produced distinct, macrophage-dependent changes in structure morphology (Fig. 5). Doxorubicin compacted structures in CT2A alone and with M0- or M1-like macrophages but not with M2-like macrophages, while STING agonism acted on M0- and M2-like co-cultures and had no clear effect on tumor cells alone. This shows that macrophage presence and state change how tumor architecture responds to perturbation.

Our minimal computational cell-adhesion models provide a physical framework for generalizing these observations. By modeling local myeloid activity as reduced effective tumor cohesion, our models reproduced the direction of the empirical transition from connected tumors to fragment formation and dispersal. In both models, weakening tumor cohesion increased fragment formation and exposed the tumor boundary to the surrounding medium. The models differed in where along the abundance axis fragmentation occurred: in the single-pixel model, tumors remained connected at low myeloid abundance even at high η, whereas in the CPM high η fragmented tumors at all sampled ratios. The models therefore agree on the effect of weakening, not on the ratio at which fragmentation occurs. Our models were not intended to directly simulate canonical macrophage polarization or specify the specific molecular adhesion mechanism responsible for tumor fragmentation. Instead, they show that myeloid-dependent weakening of tumor cohesion is sufficient to reproduce the *in vitro* transitions in tumor architecture. The models do not explicitly specify which macrophage activation state corresponds to high- or low-η regimes. Instead, our polarization data (Fig. 3; Supplementary Table 1) indicate that, at 1:1, M1-like macrophages behave as a higher-η, more cohesion-disruptive state than M2-like macrophages (non-overlapping CIs), with M0-like indistinguishable from either, providing a candidate mapping between macrophage identity and this parameter. The fact this abundance- and η-dependent fragmentation transition was independently reproduced using a structurally distinct Cellular Potts Model, in which tumor cell compactness emerges from an area constraint rather than simply pairwise adhesion, suggests that this transition reflects a general physical consequence of local cohesion weakening, rather than an artifact of either model’s specific representation of cell shape. This provides a simplified basis for future studies examining candidate mediators of tumor cohesion, including integrin signaling, actomyosin contractility, N-cadherin-associated cell-cell adhesion, ECM remodeling, and paracrine inflammatory signaling.

Our results parallel recent work in lung and pancreatic spheroids, in which macrophages nucleate multiple tumor aggregates through CD11c- and CD11b-dependent adhesion during aggregate formation but not in established spheroids [9]. That study proposes that macrophages coat aggregate surfaces and limit their fusion, producing fragments without weakening tumor-tumor cohesion, whereas our model assumes local weakening of tumor-tumor cohesion. Our data cannot distinguish these mechanisms, and both may contribute. Pretreating BV2 cells with inhibitors of actin polymerization, FAK, or YAP/TAZ reduced fragmentation (Supplementary Fig. 3), which is consistent with, but does not demonstrate, adhesion- or cytoskeleton-dependent fragmentation. Inflammatory activation has been reported to increase macrophage CD11b and CD11c expression[54–56], which would predict stronger adhesion by M1-like cells, but we did not measure integrin expression or test integrin blockade. Added macrophages and conditioned medium did not erode already formed spheroids (Fig. 3F), so in our system the effect depends on myeloid cells being present as the tumor mass assembles. Whether this holds in vivo, where myeloid cells infiltrate established tumors, remains untested.

Several limitations should be considered. The human spatial cohorts were small (10 patients with ≥2 sections), Visium spots mixed cell types, and tumor domains were not pathology-validated, so they could not test the association. The experimental systems are murine and simplified: BV2 cells and cytokine-polarized BMDMs do not capture human myeloid diversity, switching from BV2 to BMDMs changes lineage as well as state, and CD11b does not separate microglia from infiltrating macrophages in vivo. Non-malignant brain cells were not tested as controls, and 3T3 fibroblasts are not a brain-parenchymal population. Phase-contrast structure area in the drug experiments includes macrophages. Both computational models are two-dimensional, whereas spheroids are three-dimensional. Dimensionality affects the position and width of the transition: for random mixtures, the critical myeloid fraction is ≈0.41 on a 2D square lattice (validated in Supplementary Fig. 5C) but ≈0.69 on a 3D simple cubic lattice, and more neighbors and rearrangement routes in 3D can change transition width. The models therefore support the qualitative effect of cohesion weakening, not the specific ratios at which fragmentation occurs. Finally, the relationship between fragmentation and invasion may not generalize to multicellular in vivo microenvironments. The system can be extended to address these gaps, since human myeloid cells, additional stromal populations, and tunable stiffness can be introduced without changing the readouts.

In summary, increasing myeloid abundance destabilized tumor architecture in these *in vitro* systems, and macrophage state shifted that instability toward either fragmentation or cohesive, protrusive spread. A minimal cell-adhesion model in which myeloid cells locally weaken tumor-tumor cohesion reproduced the abundance-dependent transition, and the response of established tumor-macrophage cultures to doxorubicin and a STING agonist depended on macrophage state. Public human spatial data showed that architecture and myeloid programs both vary across patients but were too limited to test their relationship. By pairing a collagen-hyaluronic acid matrix of defined mechanics with quantitative readouts of tumor architecture, this system allows immune state and matrix properties to be varied independently, and can be used to test agents that act on tumor-immune interactions, including nano-formulated immunomodulators. Most importantly, our results identify tumor cohesion, not invasive area alone, as a tractable, myeloid-state-dependent axis of GBM architecture.

## 4. MATERIALS AND METHODS

### 4.1. Human Visium spatial transcriptomic analysis

#### 4.1.1. Cohorts

We analyzed two public 10X Genomics Visium datasets. Cohort 1 (GSE318562) comprises 22 sections from 9 patients with GBM, 13 OCT and 9 FFPE. Patient identity was taken from the series batch field, and protocol is constant within each patient. Cohort 2 (GSE237183) comprises 19 fresh-frozen sections. We analyzed the 13 sections from 5 GBM patients (MGH258, ZH881, ZH916, ZH1007, ZH1019). The five ZH881 sections (infiltrating, T1-enhancing, three bulk) were treated as one patient, based on sample titles and accession order. Sections were processed with Space Ranger 1.0/1.1 (Cohort 2) or as deposited (Cohort 1). Sections with median genes per spot < 800, median UMIs per spot < 1,000, or < 500 in-tissue spots were excluded (one section, B186-01).

#### 4.1.2. Pre-processing

Spots outside tissue were removed. Counts were normalized to 10,000 per spot and log1p-transformed. Genes were retained if detected in ≥ 10 spots of a section or if they belonged to a scored gene set. For each cohort, only genes present in every included section were used, so scores are comparable across sections. Program scores were the mean log-normalized expression of the genes in a set, per spot.

#### 4.1.3. Gene sets

Pan-myeloid: AIF1, FCER1G, TYROBP, LST1, CD68, CD14, CSF1R, LAPTM5. Remodeling-associated: CD163, MRC1, MSR1, TREM2, C1QA, C1QB, C1QC. Lipid-associated: APOE, SPP1, LPL, CTSB. Inflammatory: IL1B, CCL4, CCL2, NLRP3, TLR2, CD86, TNFAIP3 (see scRNA-seq validation below). The spatial tests in Fig. 1E used an initial set of IL1B, CCL3, CCL4 and CXCL10, minus any gene absent from a cohort’s sections. Mesenchymal-like (tumor/stromal-state control): CHI3L1, VIM, CD44, FN1, TIMP1. Tumor: EGFR, SOX2, OLIG2, PDGFRA, SOX4, NES, DLL3.

### 4.2. Tumor-domain segmentation and connected-component metrics

The tumor score was smoothed over each spot’s first-ring neighbors. Tumor-enriched spots were those at or above the 75th percentile of the smoothed score, pooled across that patient’s sections. Connected components of tumor-enriched spots with < 8 spots were discarded, and the remaining spots were “accepted”. Sections with < 50 accepted spots were not tested, and patients with < 2 evaluable sections were excluded from within-patient tests. We computed four measures, each oriented so that higher means more fragmented: fragmentation, defined as 1 − the fraction of accepted spots in the largest connected domain; domains per 100 accepted spots; boundary fraction, defined as the fraction of graph edges from accepted spots that lead to non-accepted spots; satellite distance, defined as the median graph-hop distance from spots outside the largest domain to that domain (0 if none). Masks are expression-defined and were not validated against pathology.

### 4.3. Myeloid-state contrast and spatial coherence analysis

Myeloid-enriched spots were the top 30% of spots in each section by pan-myeloid score. Within these spots, the inflammatory and remodeling scores were z-scored, each was residualized on the pan-myeloid and tumor scores, and the contrast was inflammatory minus remodeling. Spatial coherence was defined as Moran’s I of this contrast on the induced neighbor graph. Tumor-myeloid contact was defined as the fraction of accepted tumor spots with at least one myeloid-enriched neighbor. The scores shown in the plots are mixed-cell program scores in 55 µm spots and not single-cell macrophage-state assignments. Importantly, marker-gene scoring cannot exclude contributions from non-myeloid stromal, vascular or glial populations to any association (see Discussion).

### 4.4. Spatial association tests and power simulation

We tested three predictors (section-mean pan-myeloid score, spatial coherence, tumor–myeloid contact) against the four fragmentation measures (12 pairs). We used within-patient partial Spearman correlation. Predictor, outcome and covariates were centered within the patient, residualized on tumor-spot fraction and log10 median UMI per spot (contact was also adjusted for pan-myeloid abundance), z-scored within cohort and concatenated for pooled analysis. P values came from 9,999 permutations within the patient. The 95% confidence intervals came from 1,000 patient-cluster bootstrap resamples. Holm correction was applied across the 12 pairs within each of Cohort 1, Cohort 2 and the pooled set. Power was simulated using the actual patient and section structure (400 datasets per true ρ from 0.20 to 0.95, 999 permutations, α = 0.05 and 0.05/16; best case, assuming normality, no measurement noise and no covariate adjustment).

### 4.5. scRNA-seq validation of program scores

We used the processed raw count matrices of GSE278450 (22 tumors, 91,336 cells; new and recurrent GBM, with recurrence labels from the GEO metadata). Each tumor was processed independently: CP10k normalization and log1p; the 2,000 genes of highest variance among genes detected in ≥ 3 cells; scaling (clipped at ±10); PCA (30 components); k-nearest-neighbor graph (k = 15); and Leiden clustering (resolution 0.8, fixed seed). Lineage scores were mean log-normalized expression of marker sets, z-scored across cells within a tumor: myeloid (MS4A6A, MS4A7, ITGAM, SPI1), T/NK (CD3E, CD2, NKG7, GZMA), oligodendrocyte (MBP, PLP1, MOBP), endothelial/mural (PECAM1, CLDN5, RGS5, PDGFRB), and glial/tumor (EGFR, SOX2, OLIG2, PDGFRA, SOX4, NES, DLL3). A cluster was called myeloid if myeloid had its highest lineage score. Tumors were included if they had ≥ 500 cells and ≥ 50 myeloid cells (20 of 22; BT356 and BT373 had no cluster typed as myeloid). For each tumor and program, specificity was the AUC (rank-based) of the program score for myeloid versus all other cells. Fig. 1C reports the median across tumors, and Fig. 1D the median per-gene AUC. A cluster was called myeloid if myeloid was its highest lineage score and PTPRC was detected in ≥ 30% of its cells. Cells with < 200 genes or > 10% mitochondrial UMIs were removed. The initial inflammatory set (IL1B, CCL3, CCL4, CXCL10) had a median AUC of 0.81. The seven-gene set was drafted from canonical inflammatory myeloid genes and filtered to genes present in all Visium sections.

### 4.6. Orthotopic CT2A implantation and tissue collection

Eight-week-old female C57BL/6J mice (Charles River, stock 0027) were anesthetized with isoflurane and stereotactically injected with 150,000 CT2A cells in 5 uL. Stereotactic injection coordinates were 2 mm lateral and 2 mm posterior to bregma and 2 mm deep from the outer border of the cranium. Mice were terminally anesthetized and transcardially perfused on day 6 (2 mice), day 10 or day 15 (3 mice) following which brains were isolated, fixed, embedded in OCT, and then sectioned at 10 micrometres.

### 4.7. Multiplex immunofluorescence imaging

Sections were stained with antibodies against CD11b (Abcam, 1:100) and Nestin (Abcam, 1:200) using sequential staining and imaging. Nuclei were stained with DAPI. Images were acquired on an Evident FV4000 laser scanning confocal microscope at 4x and 10x.

### 4.8. Quantification of in vivo tumor morphology and CD11b-Nestin colocalization

Nestin and CD11b channels were extracted from multiplexed immunofluorescence images of CT2A tumor sections at days 6, 10 and 15. Pixel-wise colocalization was quantified as Pearson’s correlation across all pixels within each field. The Nestin-positive mask was segmented by Otsu thresholding, and the area-weighted effective number of fragments was computed as (Σa_i)²/Σa_i².

### 4.9. CT2A/GEMM/BV2 spheroid culture and quantification

#### 4.9.1. Cells

CT2A (murine glioma; ATCC), GEMM-derived murine glioma cells (PDGFB-driven, Ptenfl/fl, Trp53fl/fl; gift), BV2 (murine microglia), and NIH 3T3 (mouse embryonic fibroblasts; ATCC) were cultured in Dulbecco’s Modified Eagle’s Medium supplemented with 10% fetal bovine serum and 1% penicillin/streptomycin at 37 °C and 5% CO. BMDMs were derived from female C57BL/6J mice (Charles River, stock 0027, 8 weeks). Tumor cells were labeled with CellTracker Green, BV2 cells or BMDMs with CellTracker Red and 3T3 cells with CellTracker Blue (2uM, for 30 min at 37 °C).

#### 4.9.2. Co-seeded spheroids

Tumor cells and myeloid cells were mixed at the indicated tumor:myeloid ratios and seeded in 96-well ultra-low-attachment round-bottom plates. In the constant-total design, total cells per well were held at 24,000 (tumor:BV2 7:1 to 1:1; tumor:BMDM 5:1, 3:1 and 1:1). In the fixed-tumor-number design, 24,000 CT2A cells were seeded per well and 3,000-48,000 BV2 cells were added (tumor:BV2 8:1 to 1:2), so total cell number rose with myeloid proportion. For fibroblast controls, 3T3 cells were added at 1:1 or 1:1:1 (CT2A:BV2:3T3). Spheroids were imaged on an Evident FV4000 at 4-48 h (Fig. 2I) and at days 1 and 3 (Figs. 2F-H; and 3C-E).

#### 4.9.3. BMDM-conditioned medium

M0-, M1- and M2-like BMDMs were cultured for 24 h in fresh medium, washed to remove polarizing cytokines before conditioning, and the medium was collected, centrifuged, filtered and added 1:1 to CT2A cells at seeding or 1 day after seeding.

#### 4.9.4. Sequential addition

CT2A spheroids (24,000 cells per well) were formed for 24 h and then received fresh medium, BMDM-conditioned medium, or M0-, M1- or M2-like BMDMs at a tumor:macrophage ratio of 1:1. BMDM-conditioned medium was collected from M0/M1/M2 BMDMs after 24h and washed to remove polarizing cytokines. Spheroids were imaged at day 1 and day 3 after addition.

#### 4.9.5. Image quantification

Tumor-channel images were segmented by Otsu segmentation in Fiji, with a minimum object size of 500 sq pixels. For each image we calculated the number of tumor-associated structures, the median structure area, area-weighted solidity (area divided by convex-hull area), and the largest-connected fraction (area of the largest structure divided by total tumor area). Fig. 3F (middle) used log (area_day3/area_day1) per spheroid.

#### 4.9.6. Live/dead staining

At day 1, spheroids were incubated with calcein AM (2 uM) and propidium iodide (1 uM) for 45 minutes and imaged on an Evident FV4000.

4.9.7. Macrophage pretreatment (Supplementary Fig. 3): BV2 cells were pretreated for 4 h with vehicle (0.01% DMSO), latrunculin A (10 or 100 nM), Y-15 (1 or 5 µM) or verteporfin (1 or 5 µM), washed, and co-seeded with CellTracker Green-labeled CT2A cells at 5:1, 3:1 and 1:1. Structures were counted on day 3.

### 4.10. BMDM isolation and polarization

Bone marrow was flushed from the femurs and tibias of 8-week-old C57BL/6J mice (female, Charles River), red blood cells lysed, and cells were cultured for 5 days in complete RPMI with 20 ng/mL recombinant mouse M-CSF (Sigma) to generate M0-like macrophages. For polarization, cells were treated for 24 h with 100 ng/mL LPS (Sigma) plus 50 ng/mL IFNγ (M1-like) or with 20 ng/mL IL-4 plus 20 ng/mL IL-13 (M2-like) (Sigma); M0-like cells received only RPMI. Cells were then washed with PBS and detached with Accumax before co-culture to remove residual polarizing cytokines. Cells were labeled with CellTracker Red before seeding. Polarization was not re-assessed during co-culture.

### 4.11. Flow cytometry

Cells were stained with live/dead dye and antibodies against CD86, CD64, MHC II, CD206, CD163, PD-L1 and CD172a (Biolegend) after Fc receptor blockade. Data were acquired on a FACSymphony A5 and analyzed in FlowJo 11 after gating on single, live cells. Median fluorescence intensity is shown for 3 independent BMDM preparations.

### 4.12. Three-dimensional Collagen I-MeHA hydrogel invasion assays

Hydrogels were prepared from rat tail collagen I (Thermo; final 2 mg/mL, neutralized with 1N NaOH and 10x PBS) and methacrylated hyaluronic acid (MeHA, synthesized from 10kDa sodium hyaluronate and methacrylic anhydride; final 1% w/v) with 0.05% w/v lithium phenyl-2,4,6-trimethylbenzoylphosphinate (LAP). Gels (100 µL per well, 96-well glass-bottom plates) were thermally gelled for 30 min at 37 °C and then photocrosslinked with 405-nm light for 2 min. CT2A spheroids with or without myeloid cells were embedded after thermal gelation and cultured in 50% RPMI/50% DMEM medium for 72 h.

### 4.13. Invasion imaging and quantification

Gels were imaged by an Evident FV4000 laser scanning confocal at 10x with a z-step of 2.5 micron, and shown as maximum-intensity projections. Tumor-occupied area (”invasive area”) was measured from the tumor (green) channel in calibrated images by automated Fiji analysis at 72 h and for the matched suspension spheroid at baseline. Largest-structure fraction and detached multicellular structures (Fig. 4E) were annotated manually on 3 fields per condition by blinded observers. Gels were not characterized for proliferation or viability.

### 4.14. Gel rheology

Viscoelastic properties were measured on a TA Instruments Discovery HR-20 rheometer (TRIOS 5.9.1) using a 20-mm, 1.97° stainless-steel cone-plate geometry (51-µm truncation gap) on a Peltier plate at 37 °C with a solvent trap. Gels were pre-cured and transferred. Each gel underwent three sequential tests: (i) an amplitude sweep at 6.28 rad/s (1 Hz) from ∼0.1% to ∼100% strain; (ii) a frequency sweep from 0.63 to 63 rad/s at ∼1% strain; and (iii) a stress-relaxation test after a ∼1% step strain, recorded for ∼300 s. Strain was calculated from oscillation displacement using the geometry strain constant (29.1 rad⁻¹). Friction and inertia corrections were applied by the instrument software. Stress-relaxation points more than 25% from the preceding 15-point median at the end of the record were trimmed as end-of-test artifacts. The linear viscoelastic plateau moduli (G′, G″) were the mean of valid points at ≤0.5% strain, and tan δ was G″/G′. Yield strain was the strain at which G′ fell to 90% of its plateau, and Young’s modulus was estimated as E ≈ 3G′ assuming incompressibility. All values are per gel (n = 3 independently prepared gels per condition).

### 4.15. STING agonist and doxorubicin treatment

CT2A cells alone or with M0-, M1- or M2-like BMDMs (1:1) were embedded as spheroids in Collagen I-MeHA gels as above in 96-well glass-bottom plates and allowed to equilibrate for 24 h. Medium was then replaced with fresh medium containing STG-982 (vehicle, 0.5, 5 or 10 µM) or doxorubicin (vehicle, 1, 2 or 5 µM) (6 wells per dose and condition per plate; one plate per drug per experiment). Phase-contrast images were acquired at days 0, 1 and 3 at fixed magnification (400 µm = 460 px). Wells without a spheroid at seeding were excluded. Each drug was tested in three independent experiments using the same BMDM isolation and polarization protocol.

### 4.16. Cell-adhesion computational model

#### 4.16.1. Single-pixel adhesion model

Randomized mixed tumor–myeloid aggregates were initialized on a 32×32 two-dimensional square lattice in which each site held one cell (CT2A:BV2 3:1, 2:1 and 1:1 for the representative simulations). Cells were updated by Metropolis Monte Carlo dynamics for 1 million steps. The energy of each tumor-tumor adhesion was weakened when the local BV2 density within a locally specified neighborhood exceeded a threshold (ρ_BV2 ≥ ρ_c), with the magnitude of the reduction set by η. η = 0, 3, 6, 9 and 12 were simulated. The model conserves the number of cells of each type. Each condition used n = 10 replicate simulations, with low- and high-η runs paired by initialization from the same random aggregate.

#### 4.16.2. Cellular Potts Model (CPM)

Simulations used a 56×56 square lattice with fixed (non-periodic) boundaries. Each site was medium or part of one cell. Copy attempts across the lattice edge were rejected and connected-component labeling did not wrap. Cells grew toward their target area during the dynamics. The energy was:

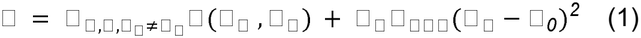

Where□is the cell index and is the cell type. Sites in the same cell contributed no contact energy. A□= 7 sites and λ = 0.4. Contact energies J (lower values mean stronger adhesion) were: tumor-tumor = -1.9, tumor-myeloid = +0.05, myeloid-myeloid = 0, tumor-medium = +0.75, myeloid-medium = +0.40. A site was “activated” (a = 1) if at least 20% of sites within a radius-3 disk (29 sites) were myeloid, recomputed each sweep. For contacts between two different tumor cells:

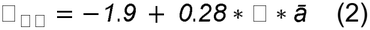

where ā is the mean activation of the two sites. Increasing η therefore weakens tumor-tumor adhesion. In the area term:

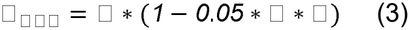

with a = activation at the updated site, so η also weakens the area constraint. Dynamics were Metropolis copy attempts: a random site and random 4-neighbor were chosen, and the site adopted the neighbor’s cell ID with probability:

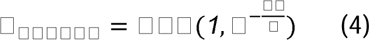

Attempts that would remove a cell’s last site were rejected, and cells were not constrained to stay connected. Simulations ran for ≈1.1 million attempts, with T annealed linearly from 0.80 to 0.30. λ, the temperature schedule and the η scaling constants (0.28 for contact, 0.05 for area) were set by manual tuning on 2:1 pilot simulations so that η = 0 gave compact aggregates and η = 12 gave dispersed fragments. They were not fitted to experimental data. The production screen comprised 9 ratios (7:1 to 1:1) × η = 0, 3, 6, 9, 12 × 10 replicates (450 runs). All η values within a replicate started from the same initial aggregate.

#### 4.16.3. Analysis

Tumor connectedness was determined by four-neighbor connected-component labeling of the tumor mask. The largest connected fraction was the largest component divided by all tumor sites (no size cutoff), and tumor fraction outside the core was one minus this. Normalized boundary exposure was the number of tumor-site edges facing non-tumor sites or the lattice edge, divided by the number of tumor sites. The BV2 fraction was myeloid sites / (myeloid + tumor sites) at the end of each simulation. Transition width k came from the four-parameter logistic fit, with 95% percentile CIs from bootstrap resampling of replicates within each BV2 fraction (500 resamples for the CPM). The trend of k with η was tested by a joint bootstrap (1,000 draws) of the Spearman correlation between η and k.

#### 4.16.4. η inversion against experimental data

For each BMDM polarization condition and CT2A:BMDM ratio, we computed the largest-connected-fraction from particle-analysis segmentation of spheroid images. The CPM η-screen (largest connected fraction at η = 0, 3, 6, 9 and 12 for each ratio, n = 10 replicates per point; Supplementary Data 1) was used as a lookup surface. Confidence intervals on η* were obtained via a double bootstrap, resampling both the experimental images and the simulation replicates at each η grid point (2,000 iterations), to propagate uncertainty from both data sources. Observed values falling outside the simulated η range (0-12) were not extrapolated and are reported as unresolved.

### 4.17. Statistical analysis

P < 0.05 was considered significant (* P < 0.05, ** P < 0.01, *** P < 0.001, **** P < 0.0001). Analyses were performed in Python 3 and GraphPad 10. Tests by figure:

#### 4.17.1. Fig. 1

Within-patient partial Spearman correlations, 95% patient-cluster bootstrap CIs with 1000 resamples, and Holm correction across 12 pairs.

#### 4.17.2. Figs. 2G-H

Two-sided Mann-Whitney tests against tumor-only control, with images as the unit (n=5 images per condition from 3 independent experiments).

#### 4.17.3. Fig. 3B

pairwise t-tests on MFI from 3 independent BMDM preparations.

#### 4.17.4. Fig. 3D-E

One-way ANOVA within each ratio followed by Tukey’s HSD, n = 7 spheroids per group. Fig. 3F: Mann-Whitney; n = 5 spheroids per condition. Fig. 3G: pairwise t-tests between M1 and M2 groups; n = 5 spheroids per condition.

#### 4.17.5. Fig. 4D

One-way ANOVA within each ratio followed by pairwise t-tests without multiplicity correction.

#### 4.17.6. Fig. 4E

Descriptive, no test.

#### 4.17.7. Fig. 5

Spearman correlation of dose rank with each metric, with ranks and permutations within experiment and Holm correction across the four conditions per drug, n = 4-6 wells per dose.

#### 4.17.8. Fig. 6

No hypothesis tests; means ± SEM of n = 10 paired simulations (6C-E); bootstrap 95% CIs for transition width (6F).

#### 4.17.9. Data availability

Public data: GSE318562, GSE237183, GSE278450.

### 4.18. Ethics

All animal procedures were approved by the MIT IACUC (protocol 2307000547).

## cRedIT author contribution statement

SAV: Conceptualization, Methodology, Software, Formal analysis, Investigation, Visualization, Data curation, Writing - original draft, Writing - review and editing. AMC: Conceptualization, Project administration, Resources, Supervision, Validation, Writing - review and editing. MZD: Conceptualization, Project administration, Resources, Supervision, Validation, Writing - review and editing. JJL: Investigation, Data curation, Visualization. CCG: Investigation, Data curation, Visualization. AK: Investigation, Methodology, Data curation. JO: Investigation, Methodology, Data curation. ZH: Investigation, Visualization. NA: Conceptualization, Supervision, Funding acquisition, Resources, Writing - review and editing.

## Data availability

The public datasets analyzed in this study are available from the Gene Expression Omnibus under accession numbers GSE318562, GSE237183 and GSE278450. All raw and processed data supporting the findings of this study, including image-quantification tables, flow cytometry data, rheology data, and simulation outputs are available in Zenodo at https://doi.org/10.5281/zenodo.25335765 [57]. The analysis and simulation code is available from the corresponding author on reasonable request.

## Declaration of generative AI use

During the preparation of this work the authors used Claude Sonnet 5.5 (Anthropic) in order to edit and restructure text, and check internal consistency of numbers and cross-references. After using this tool, the authors reviewed and edited the content as needed and take full responsibility for the content of the publication.

## Acknowledgements

The authors acknowledge technical support from the Koch Institute at MIT, in particular the Microscopy, Histology and Flow Cytometry core facilities. The authors acknowledge technical support from the Harvard Medical School Department of Immunology Flow Cytometry facility. The authors acknowledge helpful discussions with Erin O’Brien, Logan Beatty, Yongkuk Park, Tengyu He, Philip Zakas, Christopher DiRusso, Grace Smith and Pranay Satya.

---

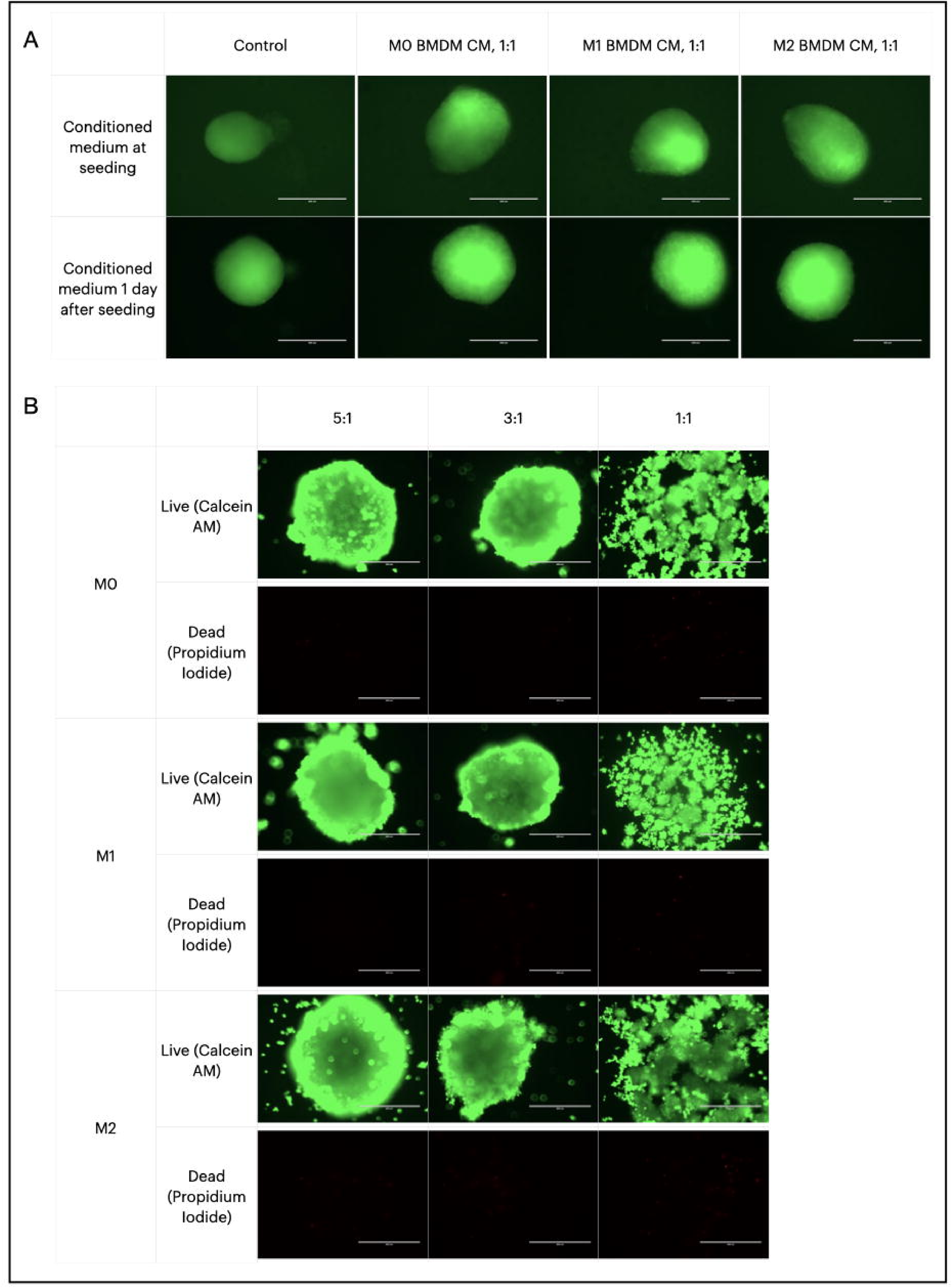

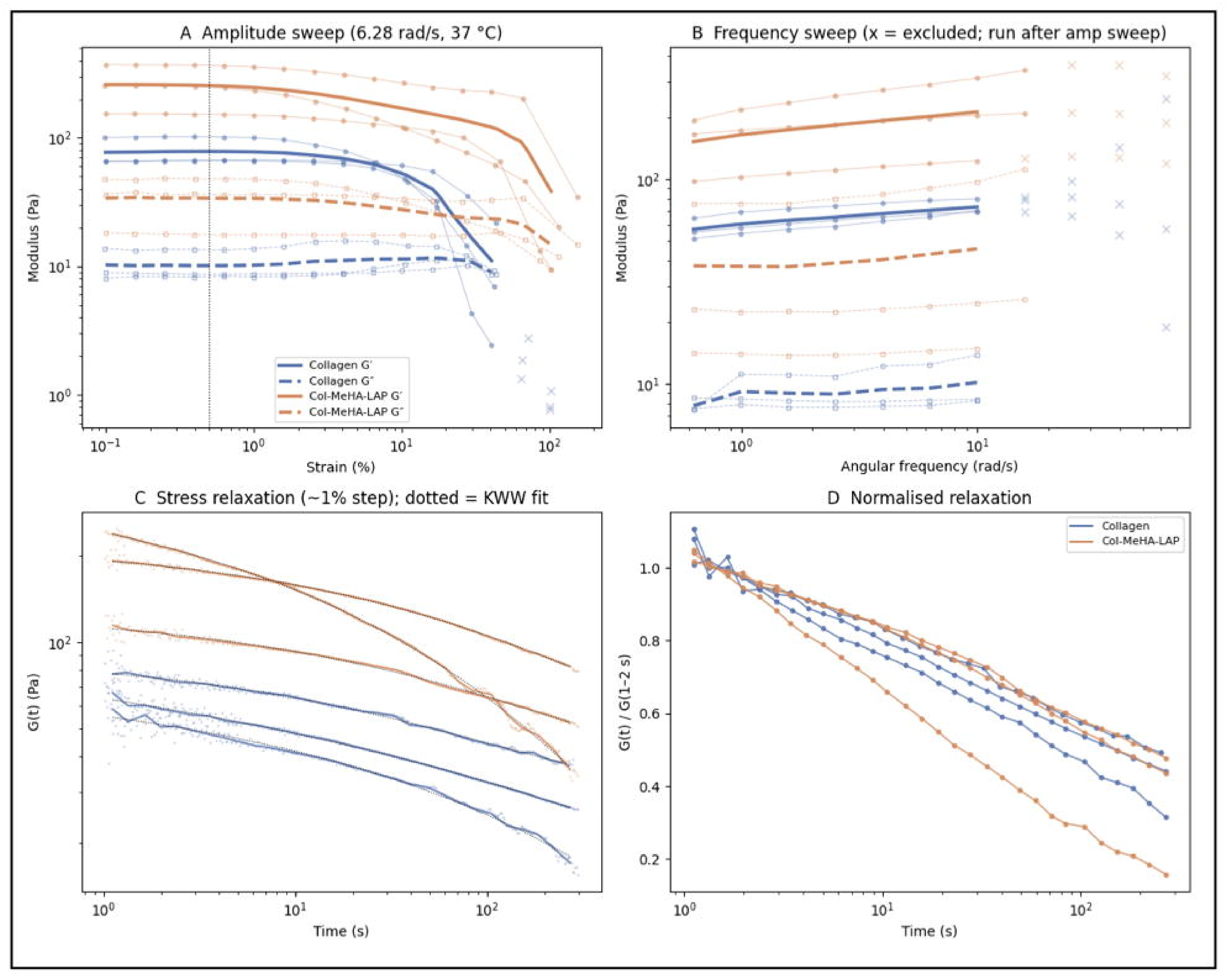

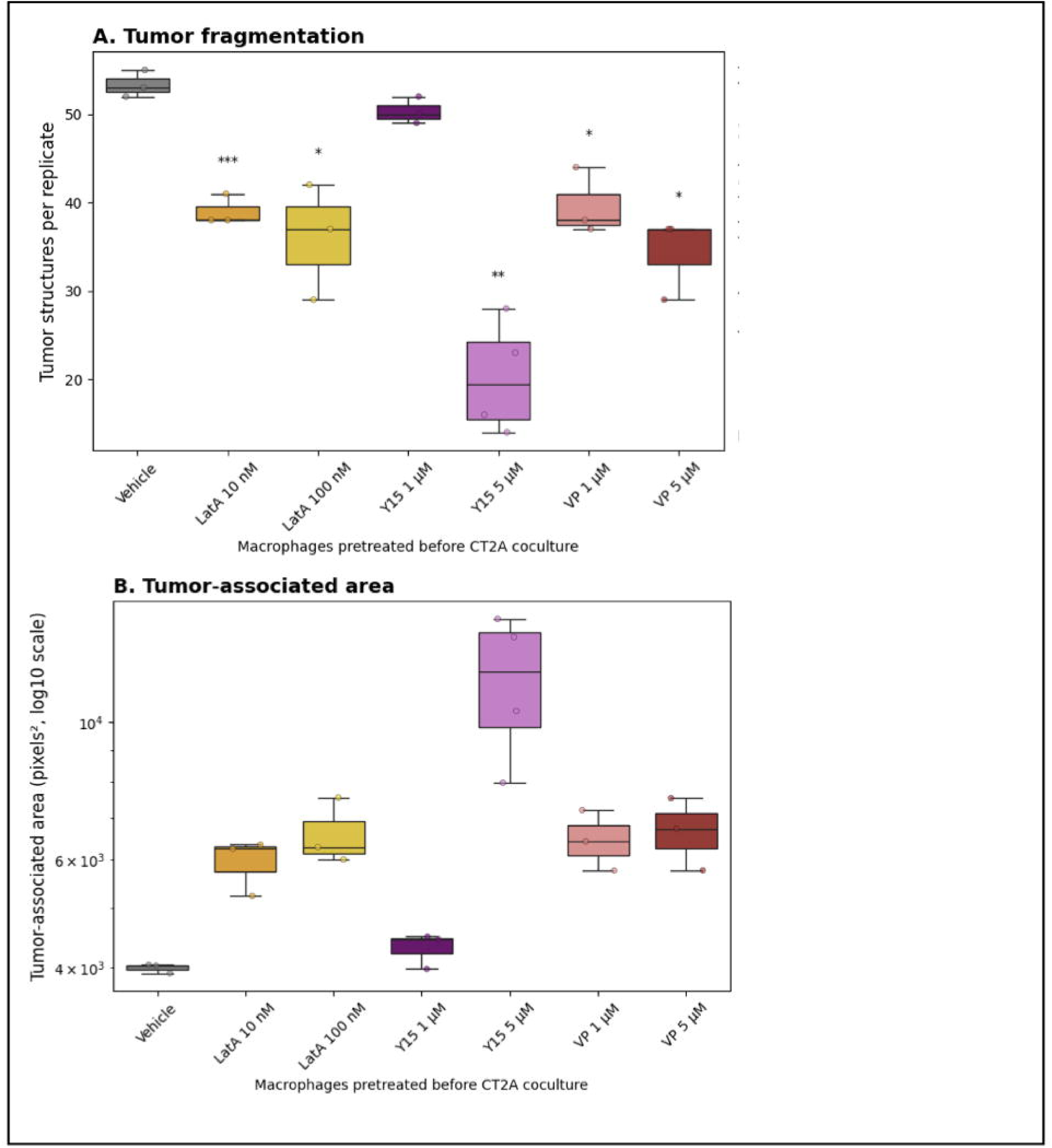

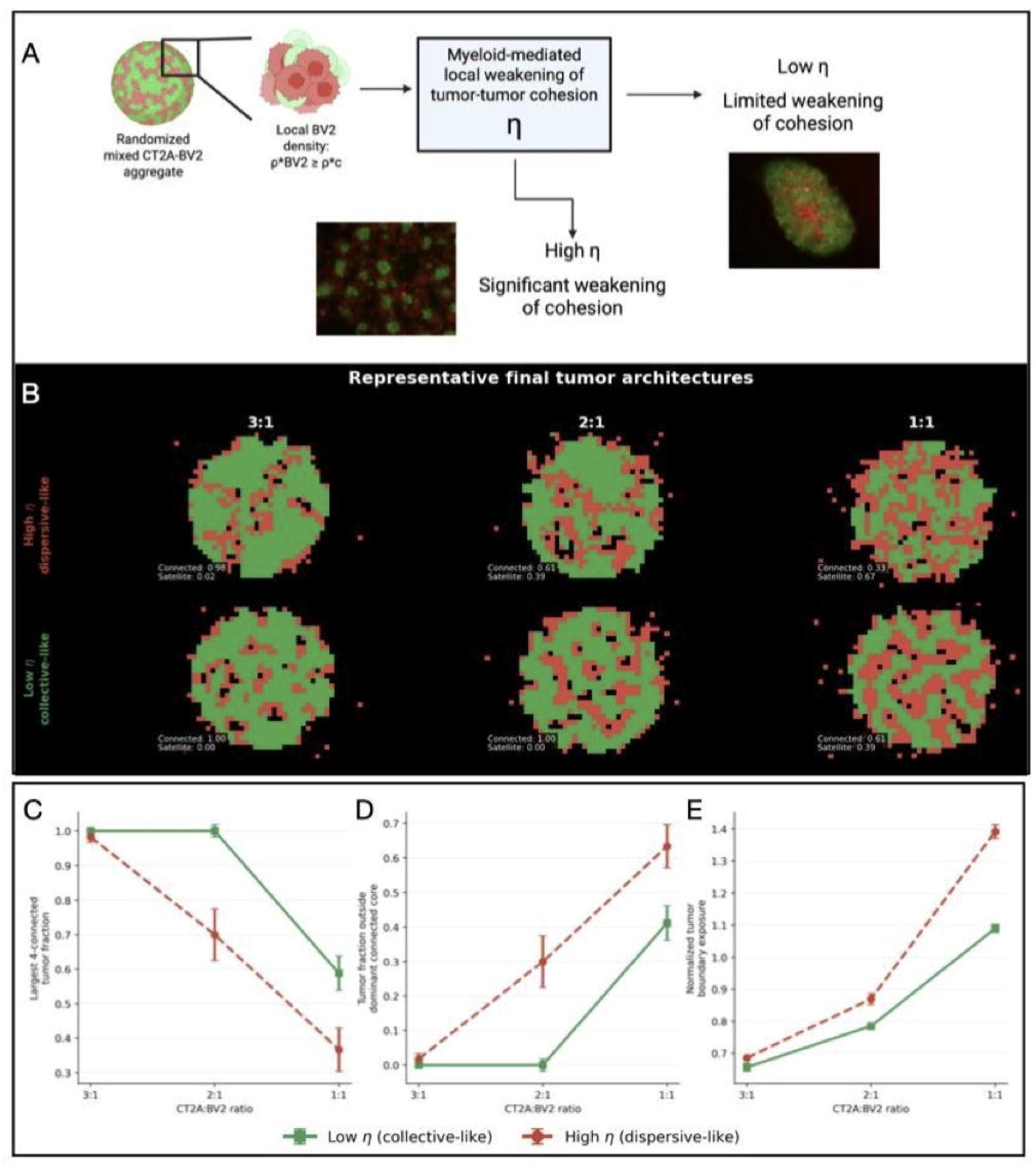

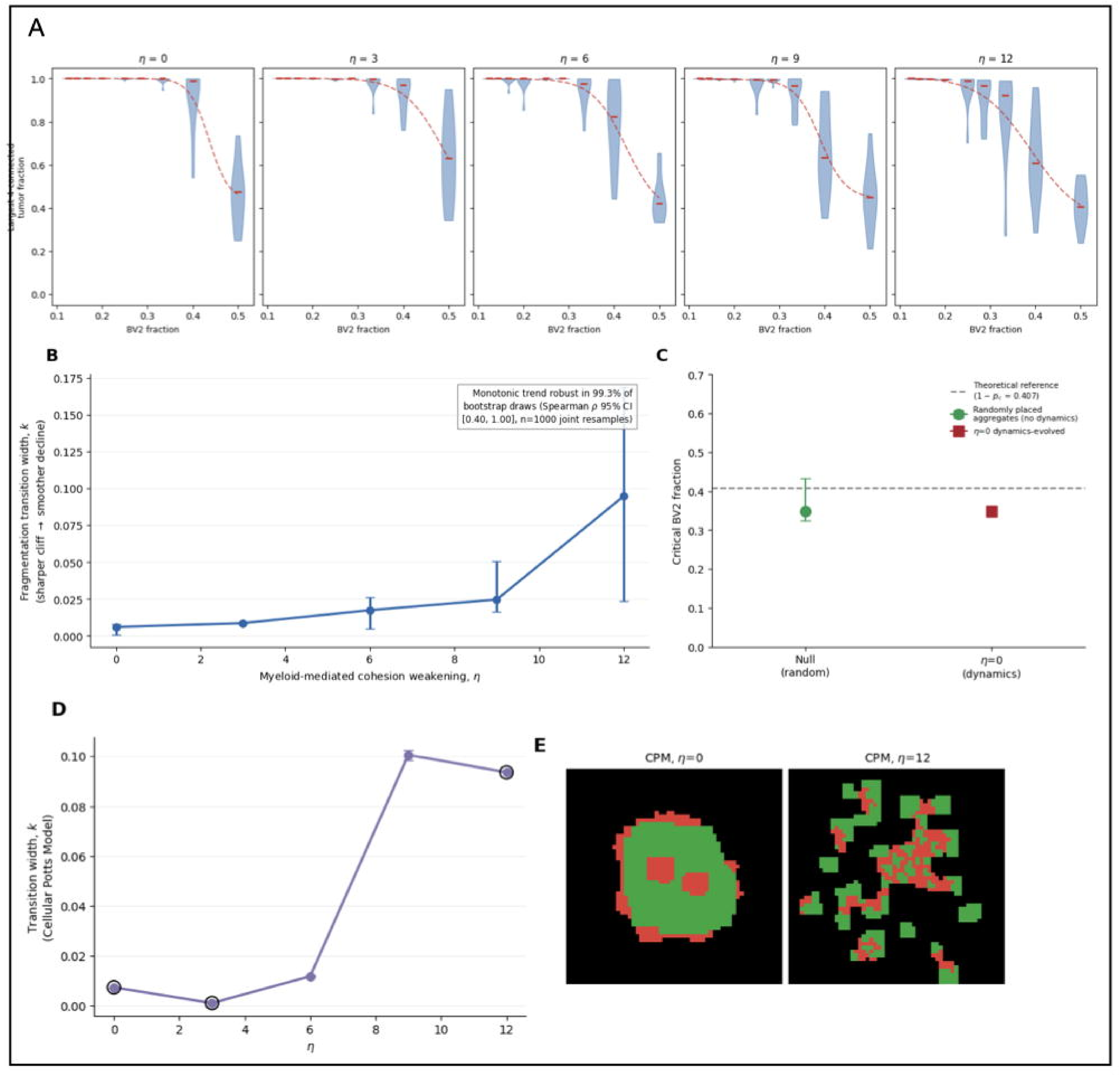

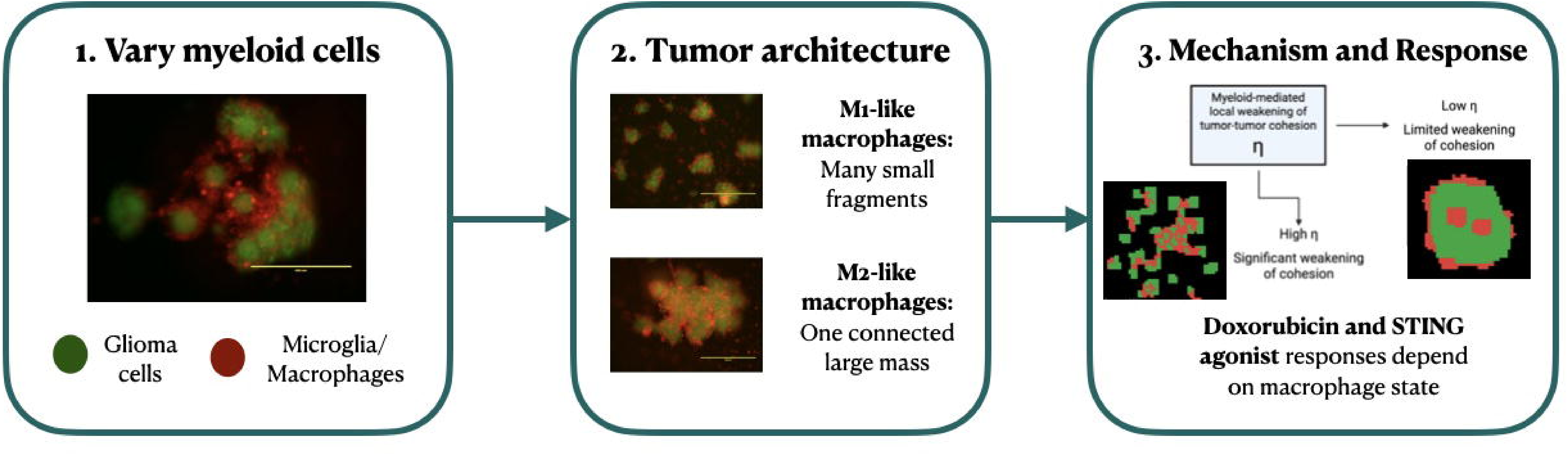

