## Supplementary Materials for "Macrophage phenotype separates tumor fragmentation from invasion in glioblastoma-immune spheroids and hydrogels"

* corresponding author, [nartzi@](mailto:nartzi@mit.edu)bwh.harvard.edu

**SUPPLEMENTARY MATERIALS**

| **Condition** | **Ratio** | **η^*^** | **CI_low** | **CI_high** |
| --- | --- | --- | --- | --- |
| **BV2** | 7:1 | 3.32 | 3.08 | 3.65 |
| **BV2** | 5:1 | 3.44 | 3.32 | 3.68 |
| **BV2** | 3:1 | 4.69 | 3.75 | 6 |
| **BV2** | 2:1 | 11.42 | 9.31 | 11.95 |
| **BV2** | 1:1 | 7.72 | 6.7 | 8.84 |
| **M0** | 5:1 | 3.3 | 3.18 | 3.49 |
| **M0** | 3:1 | 2.35 | 1.15 | 3.37 |
| **M0** | 1:1 | 5.09 | 4.24 | 6.21 |
| **M1** | 5:1 | 3.4 | 3.29 | 3.63 |
| **M1** | 3:1 | 2.84 | 1.46 | 3.42 |
| **M1** | 1:1 | 6.37 | 5.36 | 7.29 |
| **M2** | 5:1 | 3.38 | 3.27 | 3.6 |
| **M2** | 3:1 | 2.32 | 1.22 | 3.34 |
| **M2** | 1:1 | 3.4 | 0.98 | 4.31 |

***Supplementary Table 1:*** *Fitted η values from Cellular Potts Model (CPM) inversion against experimental largest-connected-fraction, by myeloid condition and CT2A:myeloid ratio.*

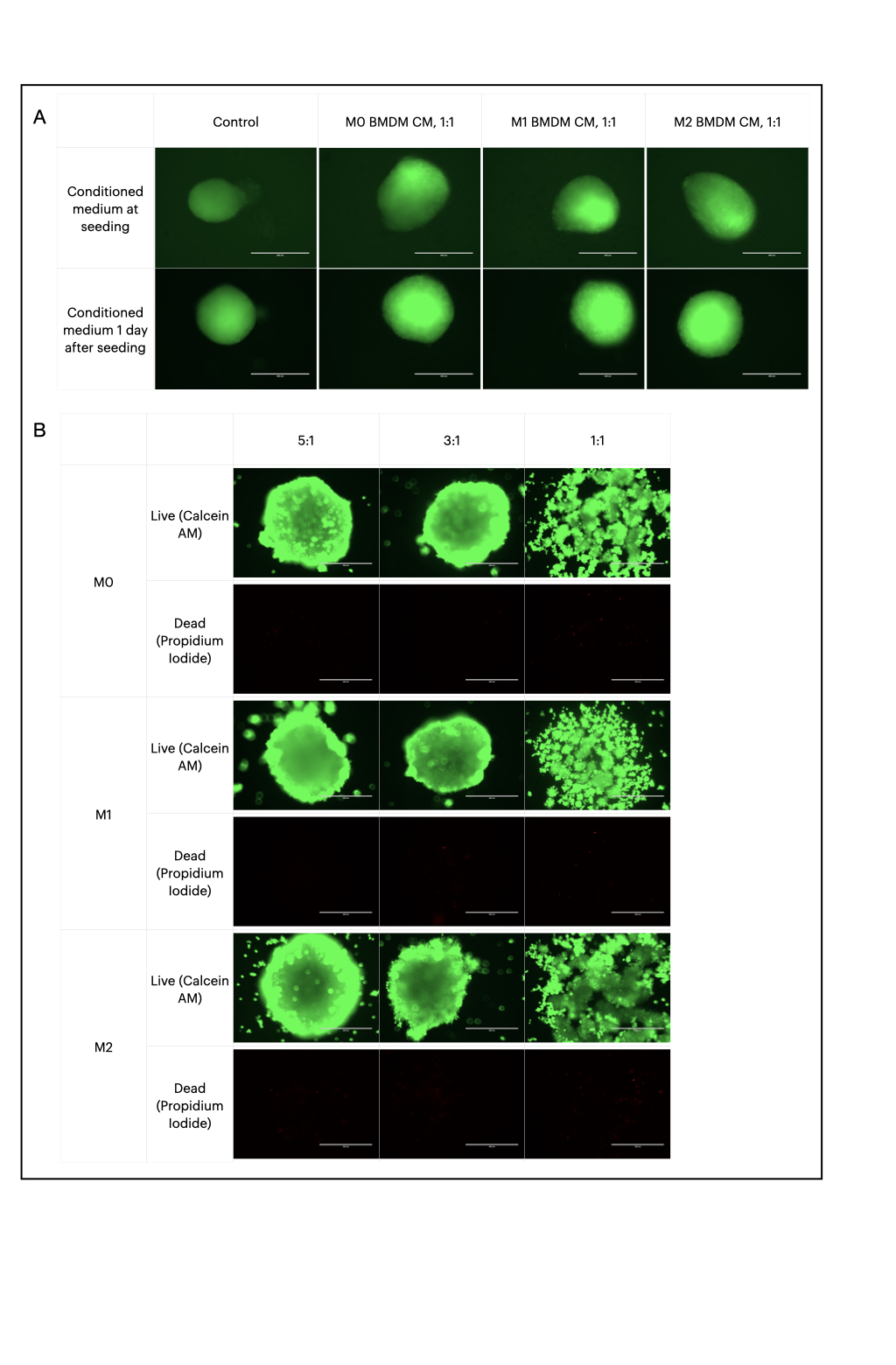

***Supplementary Figure 1:*** *(A) CT2A spheroids exposed to M0-, M1- or M2-like BMDM-conditioned medium (1:1) at seeding or one day after seeding. (B) Live/dead imaging of CT2A spheroids co-cultured with M0-like, M1-like, or M2-like BMDMs across tumor-to-macrophage ratios at day 1 post-seeding. Viable cells are labeled with calcein AM (green) and nonviable cells with propidium iodide (red). These data indicate that widespread cell death does not explain the previously observed fragmentation. Scale bars = 400 μm.*

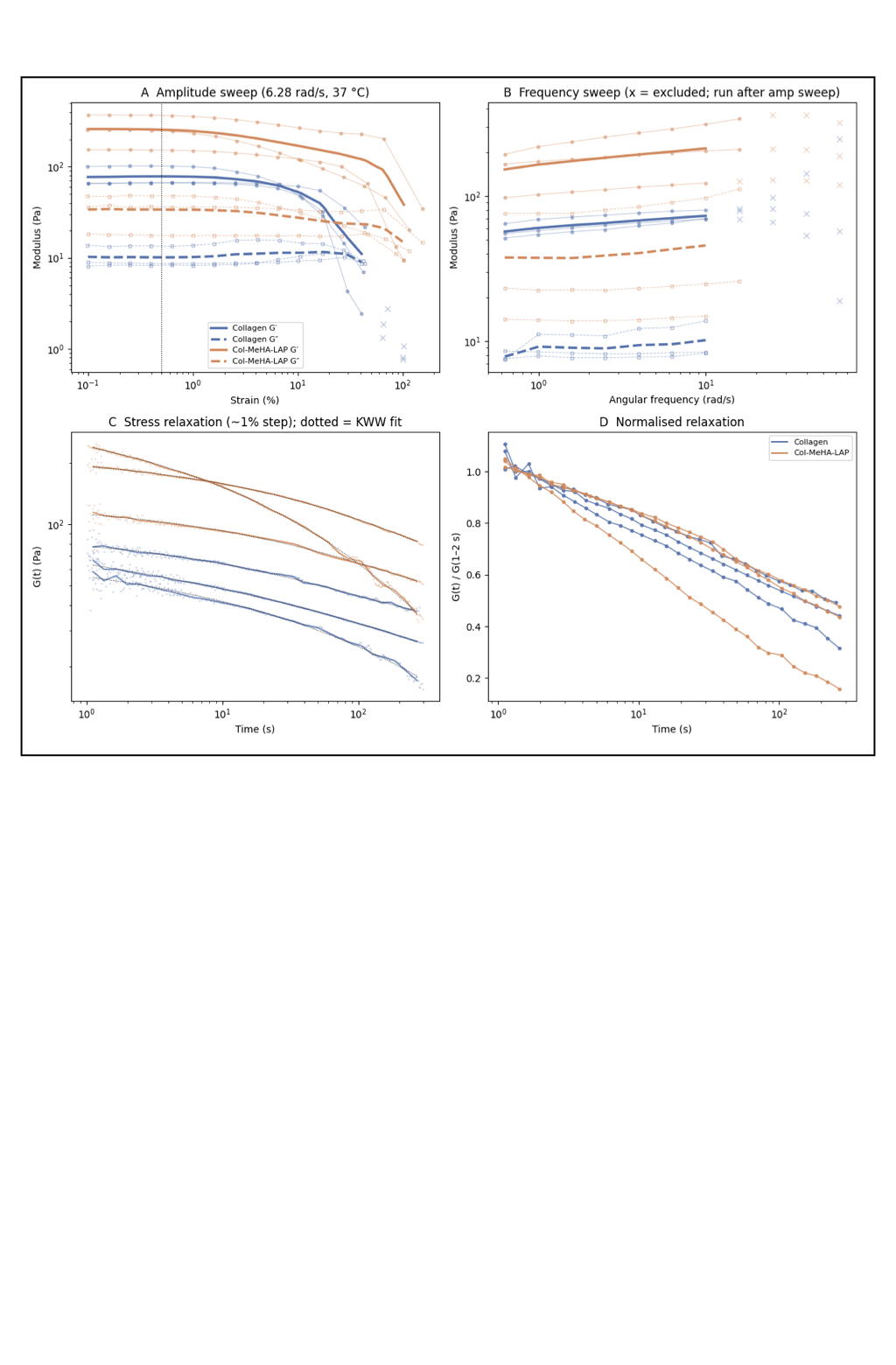

***Supplementary Figure 2:*** *(A) Storage (G′, solid) and loss (G″, dashed) moduli versus oscillatory strain for collagen I (blue) and dual-crosslinked collagen I-MeHA-LAP gels (orange), measured at 6.28 rad/s and 37 °C. Thin lines are individual gels (n = 3 per condition); thick lines are geometric means across gels. Crosses mark points excluded for inertia-dominated or low-torque data. The dotted line marks the upper bound of the linear viscoelastic region (0.5% strain) used to define plateau moduli. (B) Frequency sweep and (C) stress relaxation in the linear regime. (D) Normalised relaxation. Gels were prepared as in Fig. 4A (2 mg/mL collagen I; for crosslinked gels, 1% MeHA and 0.05% LAP; 30 min at 37 °C, then 405 nm for 2 min). Measurements used a 20 mm, 1.97° cone-plate geometry with a solvent trap.*

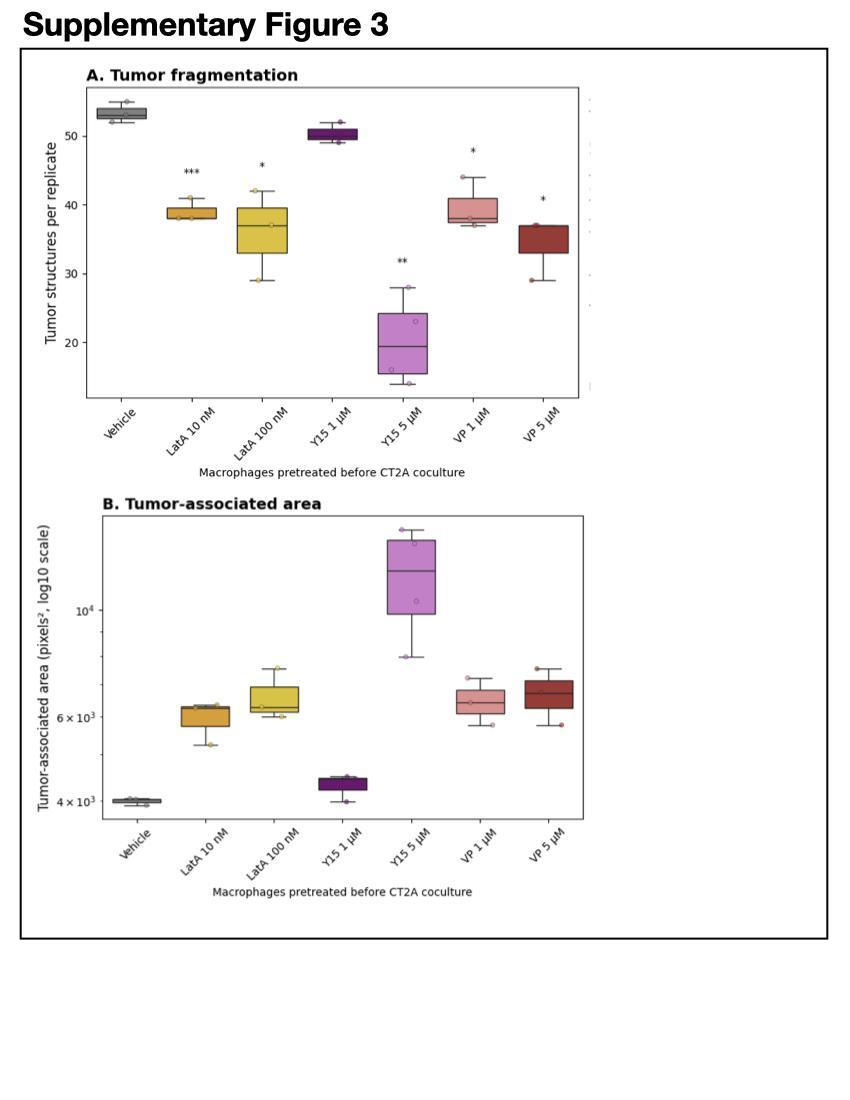

***Supplementary Figure 3:*** *(A) Tumor-associated structure number per replicate following pre-treatment of macrophages with vehicle (0.01% DMSO), latrunculin A (targets actin polymerization, 10 nM and 100 nM), Y-15 (targets focal adhesion kinase, 1 uM and 5 uM), verteporfin (targets YAP/TAZ, 1 uM and 5 uM). (B) Tumor-associated area following the same macrophage pre-treatments. These studies provide preliminary evidence that pharmacologic manipulation of macrophage cytoskeletal or signaling pathways can alter (but not completely rescue) tumor fragmentation.* ***Statistics:*** *Significance after one-way ANOVA with Tukey’s correction is annotated above each treatment, with the number of asterisks corresponding to the p-value. n=3 per group, co-seeding ratio is 1:1.*

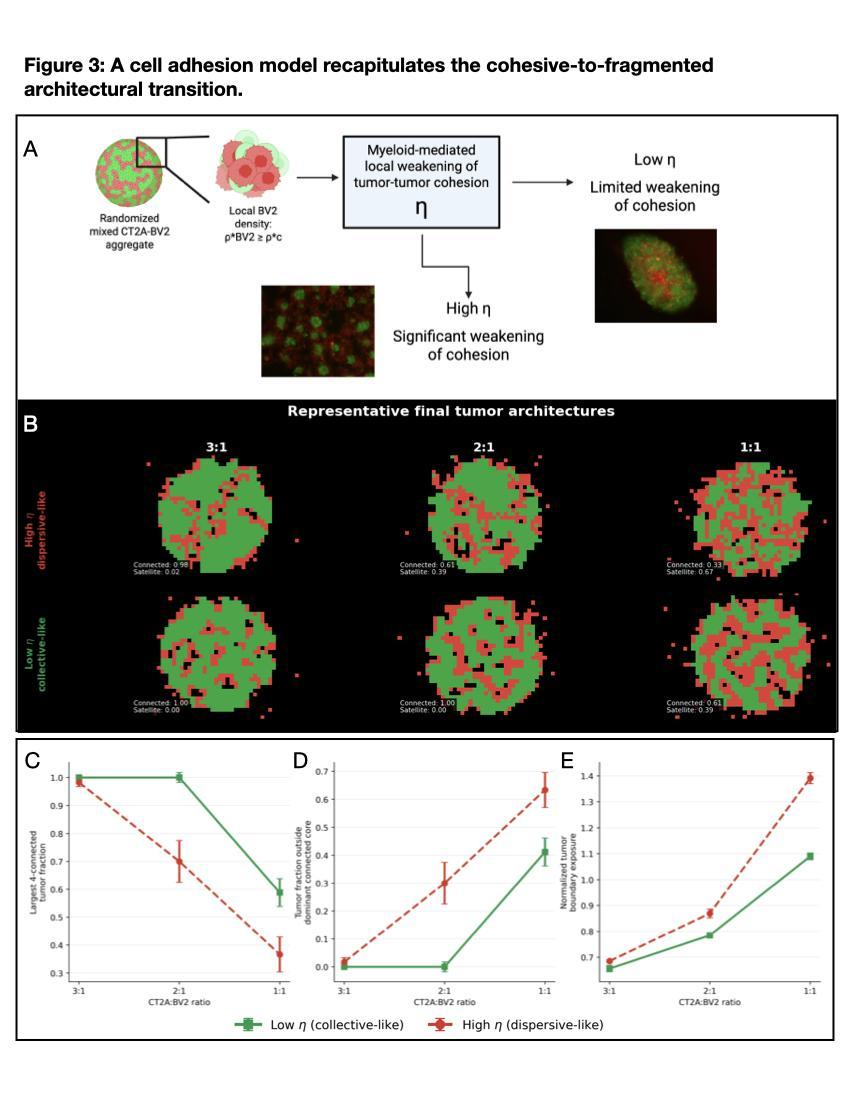

***Supplementary Figure 4:*** *(A) Schematic of the two-dimensional computational minimal cell-adhesion model. We initialized randomized mixed aggregates of CT2A and BV2 cells at varying ratios on a lattice. We used local BV2 density to model myeloid-mediated weakening of tumor cohesion, represented by an order parameter η. Low η produces limited cohesion weakening (and therefore a connected tumor architecture), whereas high η produces significant cohesion weakening and boundary disruption. (B) Representative end-of-simulation architectures at 3:1, 2:1, and 1:1 CT2A:BV2 ratios under high- and low-η conditions. Tumor cells are visualized in green and myeloid cells in red. We selected representative simulations as those closest to the median group architecture across connectedness, tumor fragment burden, and tumor boundary exposure. (C) Largest connected tumor fraction, (D) Tumor fraction outside the dominant connected core, and (E) Normalized tumor boundary exposure are quantified across end-of-simulation snapshots. We quantified tumor connectedness using four-neighbor connected-component analysis, so diagonal lattice contact was not considered physical tumor continuity. Lines indicate mean and error bars indicate SEM across n=10 paired simulations initiated from matched randomized aggregates.*

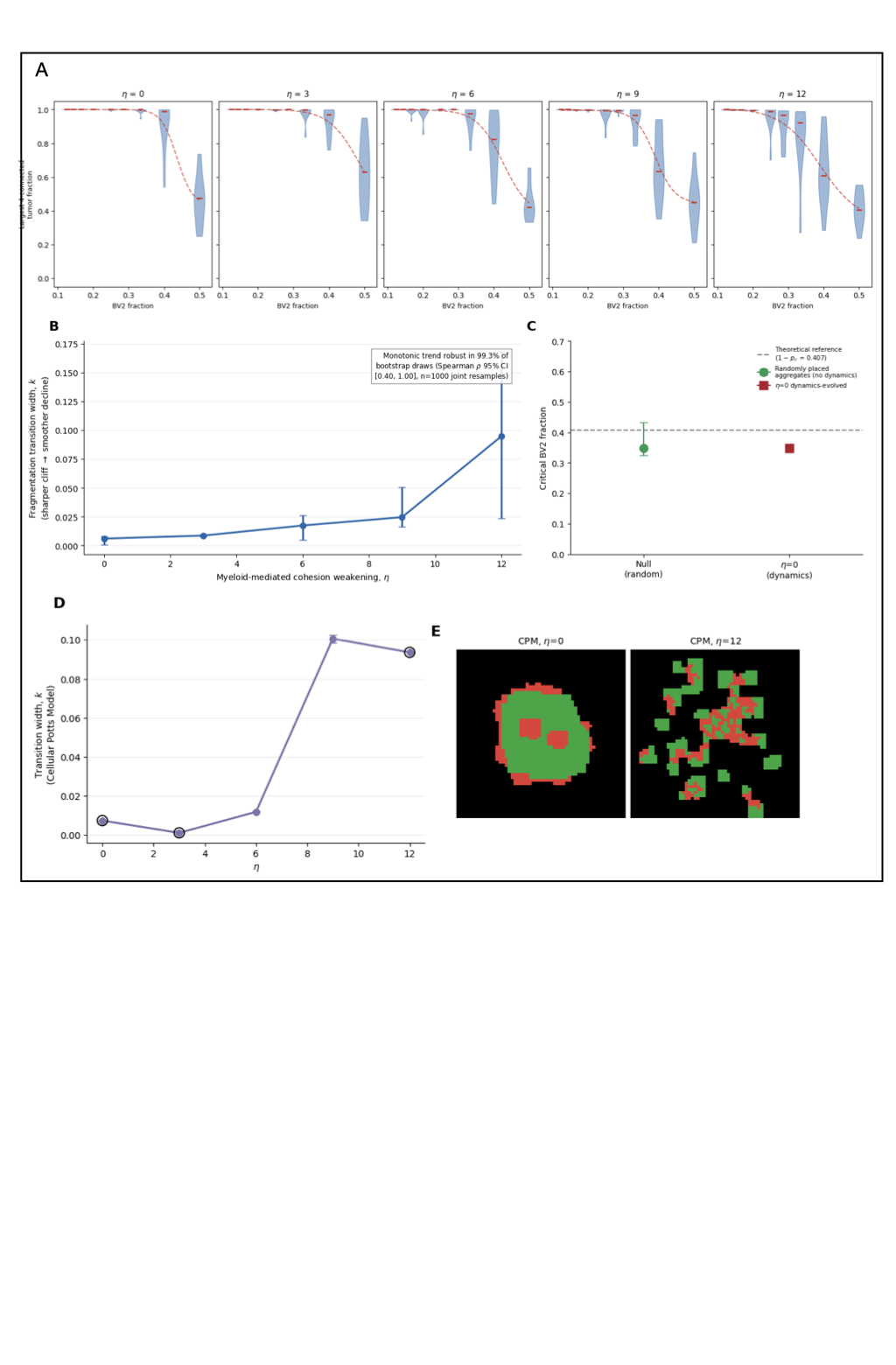

***Supplementary Figure 5:*** *(A) Largest connected tumor fraction as a function of BV2 fraction, shown as violin distributions across replicate simulations (n=10 replicates per point) at η = 0, 3, 6, 9, and 12 in the single-pixel adhesion model. Red dashed lines show the fitted four-parameter logistic decay at each η. (B) Fitted transition width (k) as a function of η in the single-pixel model, with bootstrap 95% confidence intervals (1000 resamples per η). The increasing trend in transition width was robust to resampling uncertainty in 99.3% of bootstrap draws (joint bootstrap Spearman ρ 95% CI [0.40, 1.00]). (C) Validation of the connected-component measurement framework: the critical BV2 fraction fitted from randomly placed, pre-dynamics aggregates (green) was statistically consistent with the theoretical expectation for classical two-dimensional site percolation on an equivalent lattice (dashed line, 1 − p_c = 0.407), and was closely matched by the η = 0 dynamics-evolved aggregate (red). (D) Fitted transition width (k) as a function of η in an independent Cellular Potts Model, in which tumor and myeloid cells occupy multiple lattice pixels and compactness is governed by an area constraint rather than pairwise adhesion alone, with bootstrap 95% confidence intervals (500 resamples per η). (E) Representative Cellular Potts Model architectures at the 2:1 CT2A:BV2 ratio under low- and high-η conditions, illustrating that this distinct model reproduces the qualitative transition from connected to multicentric fragmented architecture observed in the single-pixel model (Supplementary Fig. 4) and summarized quantitatively in Fig. 6B-F.*
